# CARVE: State-Aware Single-Cell eQTL Mapping Guides Cell-Type Resolution in the Human Prefrontal Cortex

**DOI:** 10.64898/2026.11.30.770350

**Authors:** Zhiyuan Chu, Yizhuo Song, Mark Gerstein

## Abstract

Expression quantitative trait locus (eQTL) mapping provides critical insights into the genetic architecture of transcriptional regulation, yet extending it to single-cell genomics remains challenging. Conventional pseudobulk analyses aggregate cells into predefined clusters, which sacrifices statistical power in sparsely sampled populations and obscures regulatory variation along continuous cellular axes. This limitation is particularly acute in the human prefrontal cortex (PFC), where major populations such as intratelencephalic (IT) excitatory neurons and Pvalb–Sst interneurons form continuous biological gradients rather than sharp categories. These gradients raise a fundamental question: at what cell-type resolution should genetic regulation be mapped, and when should related cell types be merged or separated?

Here, we present CARVE (Cell-state-Aware Regulatory Variant–Expression mapping), a scalable Poisson mixed-effects framework that models eQTLs directly at true single-cell resolution and uses batched score testing for rapid cis-variant screening. Across 21 adult human PFC cell types, CARVE detected 27.3% more eGenes than matched pseudobulk mapping, proved substantially more resilient to cellular undersampling, and uncovered 14 additional disease loci and 25 newly prioritized genes missed by pseudobulk across Alzheimer’s disease, schizophrenia, and bipolar disorder GWAS. Incorporating genotype-by-state interactions, CARVE further resolved dynamic regulatory variation across and within neuronal subclasses, including intra-subclass gradients in L2/3 IT neurons, and revealed a synaptic regulatory program dynamically regulated during oligodendrocyte maturation.

Leveraging these state-aware estimates, we establish a quantitative framework integrating cross-cell-type effect concordance, state dependence, and cellular sampling to guide cell-type resolution decisions, determining whether pooling boosts discovery or attenuates cell-type-specific signals. Together, CARVE not only advances single-cell eQTL discovery across discrete types and continuous states, but also introduces a regulatory-genetics perspective for carving optimal cell-type resolution in complex tissues.

## Introduction

Expression quantitative trait locus (eQTL) mapping links genetic variation to gene expression and illuminates the genetic architecture of complex traits and diseases. Although population-scale single-cell RNA sequencing has enabled eQTL discovery at the single-cell level, conventional pseudobulk workflows aggregate counts within predefined clusters. This aggregation averages over heterogeneous cellular programs, reduces statistical power in sparsely sampled populations, and obscures genetic effects that vary gradually along biological gradients.

This challenge is particularly pronounced in the human prefrontal cortex (PFC). Multimodal profiling has shown that many PFC cell populations are organized not as sharply separated categories, but as continuous transcriptomic, anatomical, and functional gradients, including excitatory neurons spanning upper and deeper intratelencephalic (IT) layers, inhibitory populations along the Pvalb–Sst axis, and glial cells differentiating from oligodendrocyte precursor cells (OPCs) to mature oligodendrocytes (Emani et al., 2024). These observations raise a fundamental question: at what cell-type resolution should regulatory variation be mapped? Analyzing related cell types separately can fragment shared regulatory signals and reduce power, whereas pooling populations with divergent regulatory effects can attenuate or cancel cell-type-specific associations.

Recent methodological advances have begun to move beyond discrete pseudobulk mapping by modeling single-cell and context-dependent regulatory variation. Large-scale immune cohorts have demonstrated pervasive state-dependent eQTLs along activation and maturation trajectories using pseudobulk trajectory analyses, linear mixed models such as CellRegMap, and single-cell Poisson mixed-effects models (Yazar et al., 2022; Nathan et al., 2022; Soskic et al., 2022; Cuomo et al., 2022). More recently, scalable count-based score-testing frameworks including SAIGE-QTL and CASTIE have improved the computational efficiency of single-cell and context-interaction eQTL scanning (Zhou et al., 2026; Liu et al., 2026). In the human brain, however, large-scale single-nucleus eQTL catalogs have largely relied on pseudobulk mapping across broad, fixed cell classes (Bryois et al., 2022; Fujita et al., 2024). Moreover, existing single-cell methods generally treat cell-type definitions as a fixed upstream input, leaving unresolved how regulatory genetics should inform the choice of cell-type granularity when related populations form biological continua.

Here, we introduce CARVE (Cell-state-Aware Regulatory Variant–Expression mapping), a single-cell Poisson mixed-effects framework that fits a genotype-free null model once per gene and performs batched score testing across all cis variants. Applied to large-scale adult human PFC single-nucleus data, CARVE expands eQTL discovery, improves robustness to cellular undersampling, and sharpens disease-associated gene and cellular-context prioritization. By incorporating continuous and discrete genotype-by-state interactions, we resolve static and dynamic genetic effects across and within neuronal subclasses as well as along oligodendrocyte differentiation, uncovering a dynamic synaptic regulatory program in the oligodendrocyte lineage. Beyond association mapping, we establish a quantitative framework integrating genetic effect concordance, state dependence, and cellular sampling to guide cell-type resolution decisions, and demonstrate that closely matched transcriptional profiles can coexist with distinct genetic regulatory architectures.

## Results

### A framework for mapping cis-genetic effects across cell types and states

To map cis-genetic effects directly at single-cell resolution and evaluate alternative cell-type groupings, we developed CARVE (Cell-state-Aware Regulatory Variant–Expression mapping), a single-cell Poisson mixed-effects framework coupled with batched score testing (Fig. 1). For each gene, CARVE fits a single genotype-free Poisson mixed model using working-REML estimation and reuses the fitted quantities across all cis variants, avoiding repeated full-model fitting for every gene–variant pair. Cell-level weighted residuals, covariate projections, and state-dependent cross-products are collapsed into donor-level summary statistics, enabling rapid batched computation of score statistics, information matrices, and effect estimates for both genotype main effects and genotype-by-state interactions (Methods). This formulation preserves cell-level UMI counts while accounting for correlation among cells from the same donor.

**Figure 1.**
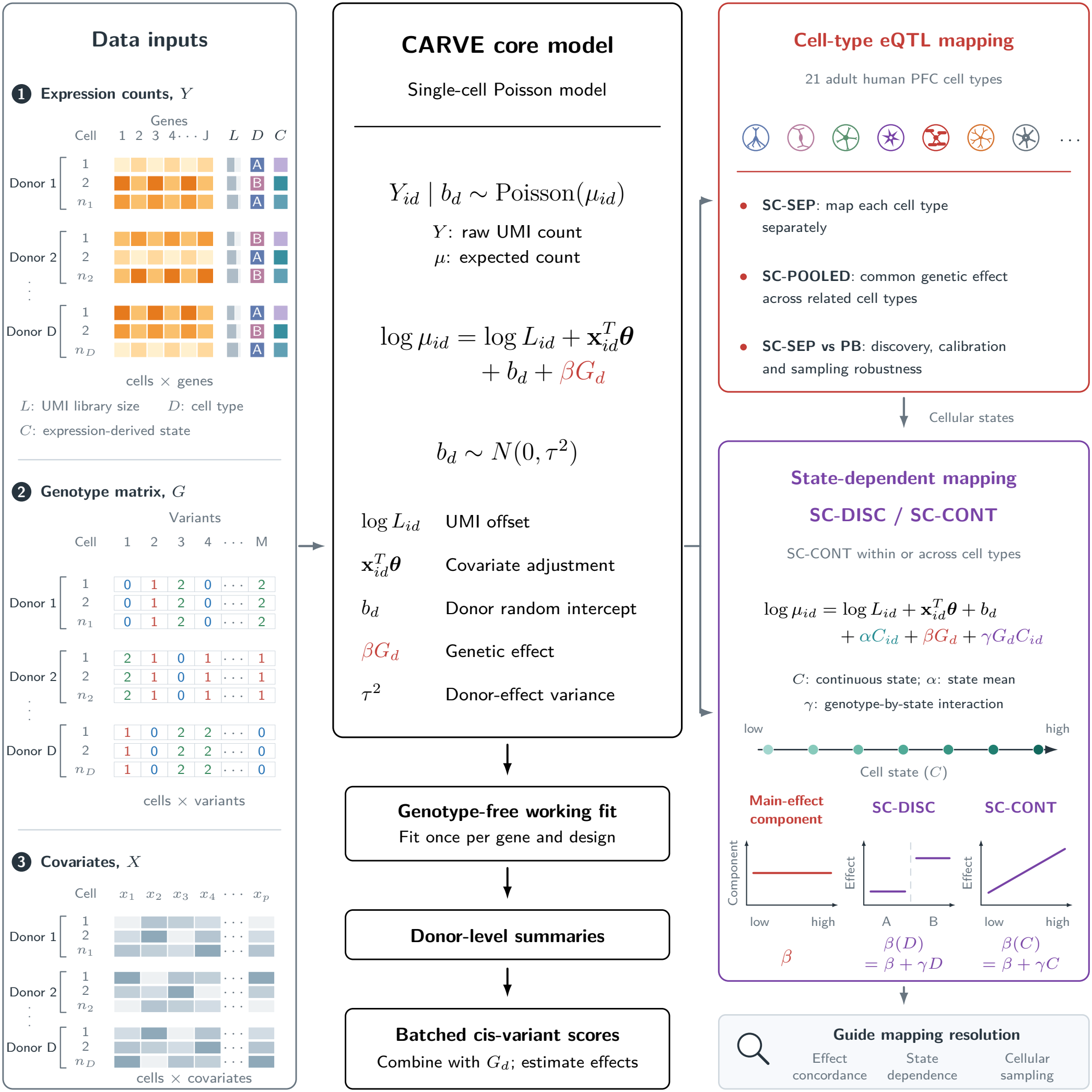
CARVE maps cis-genetic effects across cell types and states. Left, cell-level inputs comprise raw UMI counts, donor genotypes, covariates, UMI library sizes, cell-type labels and continuous cellular states. Middle, the single-cell Poisson mixed-effects model includes a UMI offset, covariate adjustment and a donor random intercept. A genotype-free working model is fitted once per gene and analysis design; reusable donor-level summaries support batched cis-variant testing and effect estimation. Right, SC-SEP analyzes individual cell types, SC-POOLED estimates a common genetic effect across related populations, SC-DISC tests a binary or ordered cell-type contrast using *D*_*id*_, and SC-CONT tests a continuous coordinate *C*_*id*_ within or across cell types. Effect concordance, state dependence and cellular sampling jointly inform mapping resolution.

We begin with cells assigned to a given cell type (separate analysis, SC-SEP). Suppressing gene and variant indices for compactness, let *Y*_*id*_ denote the raw UMI count in cell *i* from donor *d* within that cell type. All model parameters are gene-specific. Under the alternative model, we specify

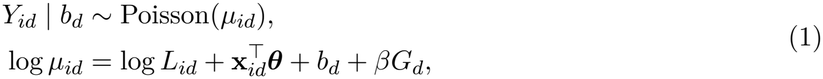

where *L*_*id*_ is the cellular UMI library size, **x**_*id*_ contains fixed-effect covariates, *b*_*d*_ ∼ *N* (0, *τ* ^2^) is a donor-level random intercept, and *G*_*d*_ is the genotype dosage of the tested cis variant. The genotype-free null model omits the genotype term while retaining all covariates and design-specific mean terms. Fitting equation (1) independently within each annotated cell type defines SC-SEP, yielding cell-type-specific genetic effect estimates.

Within a cell population, transcriptional variation often follows structured cellular states below the level of a cell type. To capture genetic effects that vary with cellular state, we extend equation (1) to include a state coordinate *C*_*id*_ and its interaction with genotype:

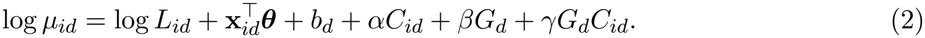

The genetic effect therefore varies along the state axis as

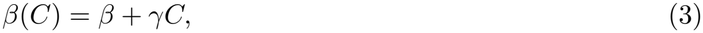

where *β* is the genotype main effect at the reference state (*C* = 0) and *γ* captures the change in genetic effect per unit increase in *C*. Depending on how cellular state is encoded, this formulation yields two models: the continuous-state model (SC-CONT), where *C*_*id*_ is a continuous trajectory or expression-derived coordinate, and the discrete-state model (SC-DISC), where the state term uses discrete coding (*D*_*id*_ in Methods). Crucially, continuous state modeling does not require merging multiple cell types and applies equally within an individual cell type or across related populations.

To evaluate when related cell types should be merged or kept distinct, we next consider pooling selected related cell types into a single combined group. Under the pooled analysis (SC-POOLED), equation (1) is fitted across the merged cells with a single shared genotype coefficient, testing whether pooling boosts discovery of common genetic effects. Within the same merged group, applying SC-CONT models genetic effect variation along a continuous axis spanning the pooled cell types, whereas applying SC-DISC treats the original cell-type annotations as discrete states (or pseudo-states) to directly test between-type effect differences. In our PFC analyses, for example, SC-DISC uses binary contrasts for two-cell-type pairs (Pvalb–Sst and OPC–Oligo) and an ordered laminar coordinate across L2/3, L4, L5, and L6 IT neurons.

In both state-dependent models, we test the genotype main effect (*β*) and the genotype-by-state interaction (*γ*) as separate conditional components (Methods). Throughout this study, an eGene refers to a gene with at least one significant cis-association, and an eQTL denotes the association between an eGene and its lead cis variant. Within SC-CONT and SC-DISC, we refer to genes significant for the main-effect component as static eGenes and those significant for the interaction component as dynamic eGenes (which can overlap at the gene level). Table 1 summarizes the four CARVE analysis designs.

**Table 1:** Analysis designs implemented in CARVE.

| **Design** | **Cell populations** | **State representation** | **Genetic effects modeled** |
|---|---|---|---|
| **SC-SEP** | Each annotated cell type analyzed separately | None | Cell-type-specific genotype effect (*β*) |
| **SC-POOLED** | Related cell types merged into one group | None | Shared genotype effect (*β*) across merged cell types |
| **SC-CONT** | Single cell type or merged related cell types | Continuous state coordinate (*C<sub>id</sub>*) | Genotype main effect (*β*) and continuous genotype-by-state interaction (*γ*) |
| **SC-DISC** | Merged related cell types | Discrete state coding (*D<sub>id</sub>*; binary or ordered original cell-type labels) | Genotype main effect (*β*) and discrete between-type interaction (*γ*) |

### Single-cell modeling expands cis-eQTL discovery and improves robustness to cellular undersampling

In a matched comparison with pseudobulk (PB) mapping across 21 adult human prefrontal cortex (PFC) cell types, SC-SEP consistently expanded cis-eQTL discovery (Supplementary Fig. 1). Using identical donors, cis-variant sets, gene-level ACAT aggregation, and within-cell-type Benjamini–Hochberg correction (Methods), SC-SEP identified more eGenes in every cell type, totaling 12,795 cell-type-level eGene discoveries compared with 10,050 for PB, a 27.3% increase (Fig. 2a,b).

**Figure 2.**
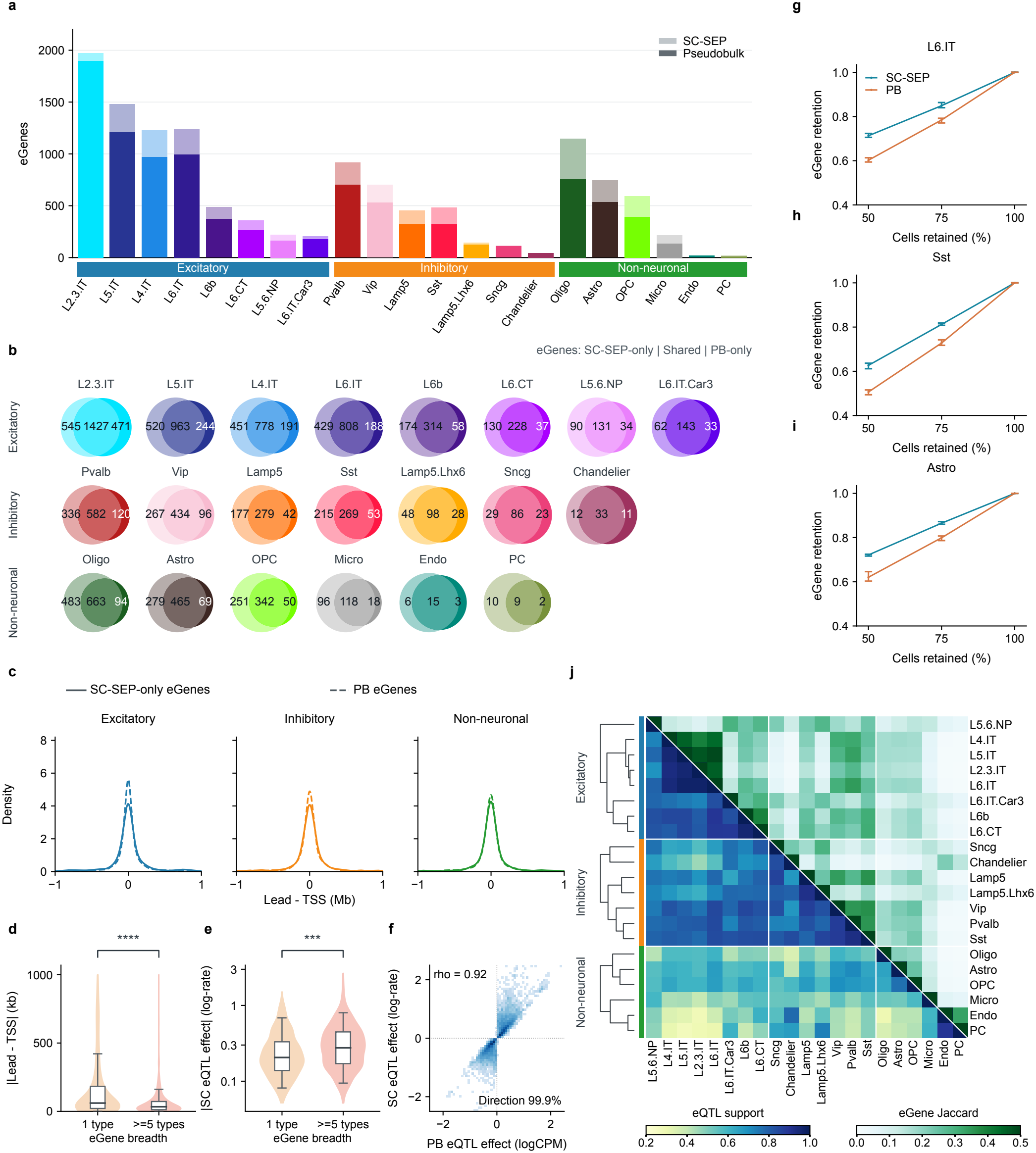
Single-cell modeling expands cis-eQTL discovery and improves robustness to cellular undersampling. **a**,**b**, eGene counts and overlap between SC-SEP and pseudobulk (PB) across 21 PFC cell types at 5% gene-level FDR. **c**, Signed lead-variant–TSS distances for SC-SEP-only and PB eGenes. **d**,**e**, Lead–TSS distance and absolute SC-SEP effect in matched sets detected in one or ≥5 cell types (769 genes per group). Matching used expression, donor detection, cis-variant count and lead MAF. Boxes show medians and interquartile ranges (IQRs); whiskers span 1.5 IQR in d and the fifth–95th percentiles in e. Significance uses two-sided TSS-block bootstrap tests, with Holm correction in e; ***, *P <* 0.001; ****, *P <* 0.0001. **f**, Allele-aligned effects at fixed PB leads (10,049 comparisons). **g–i**, Recovery of full-data eGenes after within-donor subsampling in L6 IT, Sst and astrocytes; points and bars show means and ranges across three paired subsamples. **j**, Reciprocal eQTL support below the diagonal and eGene Jaccard overlap above.

These additional discoveries retained expected cis-regulatory properties and strong statistical calibration. SC-SEP recovered 81.4% of PB eGenes, and at fixed PB lead variants, allele-aligned effect estimates were highly consistent between methods (Spearman *ρ* = 0.92; 99.9% directional agreement; Fig. 2f). SC-SEP-specific eQTLs showed the same sharp enrichment around transcription start sites (TSSs) as PB eQTLs across excitatory, inhibitory, and non-neuronal classes (Fig. 2c). Across three representative cell types (L5 IT, Sncg, and endothelial cells), donor-genotype permutations demonstrated well-calibrated SNP- and gene-level type I error across all expression tertiles; parametric Poisson null simulations were likewise well calibrated, with minor tail deviation confined to the lowest-expression endothelial tertile where counts and donor representation are sparsest (Supplementary Figs. 2 and 3; Methods).

**Figure 3.**
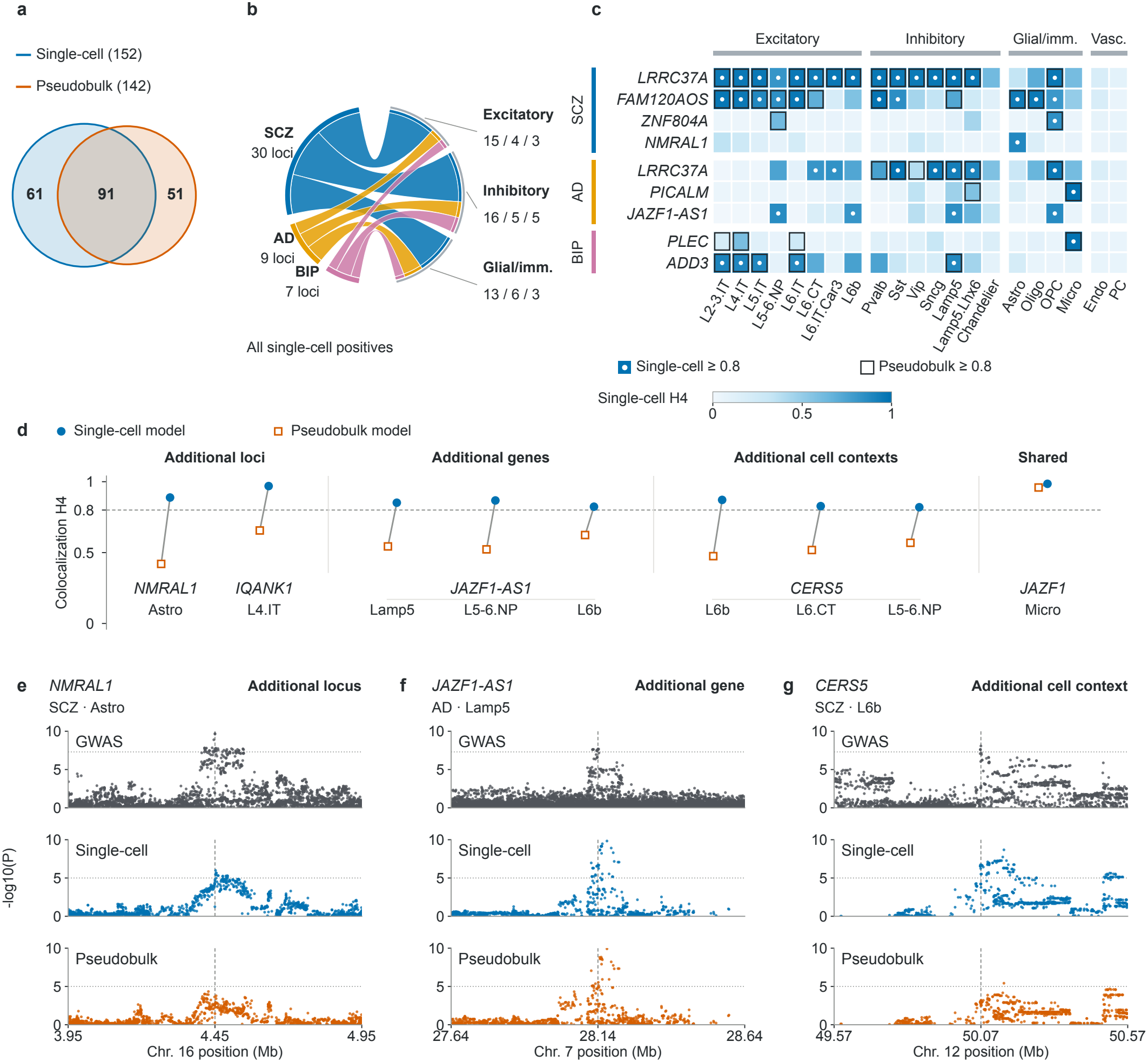
Single-cell eQTL mapping expands disease-associated genes and cellular contexts. **a**, Overlap of supported gene–cell type–disease–locus colocalizations between SC-SEP and PB. Support requires PP.H4 ≥ 0.8 using matched variants and a common GWAS coverage criterion. **b**, Supported loci across diseases and broad cell classes. Ribbon widths count loci within each disease–cell-class combination; disease totals deduplicate loci across classes. **c**, Representative profiles across 21 cell types. Colour indicates SC-SEP PP.H4; white dots and square outlines mark supported SC-SEP and PB units, respectively. **d**, Paired PP.H4 estimates illustrating additional loci, gene assignments and cellular contexts, together with a shared association; dashed line, PP.H4 =0.8. **e–g**, Regional profiles for *NMRAL1* –SCZ in astrocytes, *JAZF1-AS1* –AD in Lamp5 and *CERS5* –SCZ in L6b. Vertical lines mark GWAS leads; horizontal lines mark *P* = 5 × 10^−8^ for GWAS and 10^−5^ for eQTLs. Coordinates: GRCh38. AD, Alzheimer’s disease; BIP, bipolar disorder; SCZ, schizophrenia.

SC-SEP was also markedly more resilient to cellular undersampling. When retaining 50% or 75% of cells per donor while holding donors and covariates fixed across three paired subsamples, SC-SEP recovered 10–12 percentage points more of its full-data eGenes than PB at 50% cell retention across L6 IT, Sst, and astrocytes (Fig. 2g–i).

Comparing discoveries across the 21 cell types revealed substantial sharing at the gene level alongside high specificity of lead variants. In SC-SEP, 50.5% of unique eGenes were detected in a single cell type, whereas 82.8% of lead variant–gene pairs were cell-type-specific, mirroring the pattern in PB (Supplementary Fig. 4). Among genes testable across all 21 cell types, broadly shared eGenes (≥ 5 cell types) lay closer to the TSS than single-type eGenes (median distance 33.5 versus 60.5 kb; Fig. 2d) and carried 34.1% larger median absolute effect sizes (0.276 versus 0.205; Fig. 2e). Pairwise eGene Jaccard overlap and reciprocal eQTL support further uncovered pronounced modular sharing among intratelencephalic (IT) excitatory neurons and between Pvalb and Sst interneurons (Fig. 2j), motivating subsequent analyses of how genetic regulation behaves across related cell populations.

**Figure 4.**
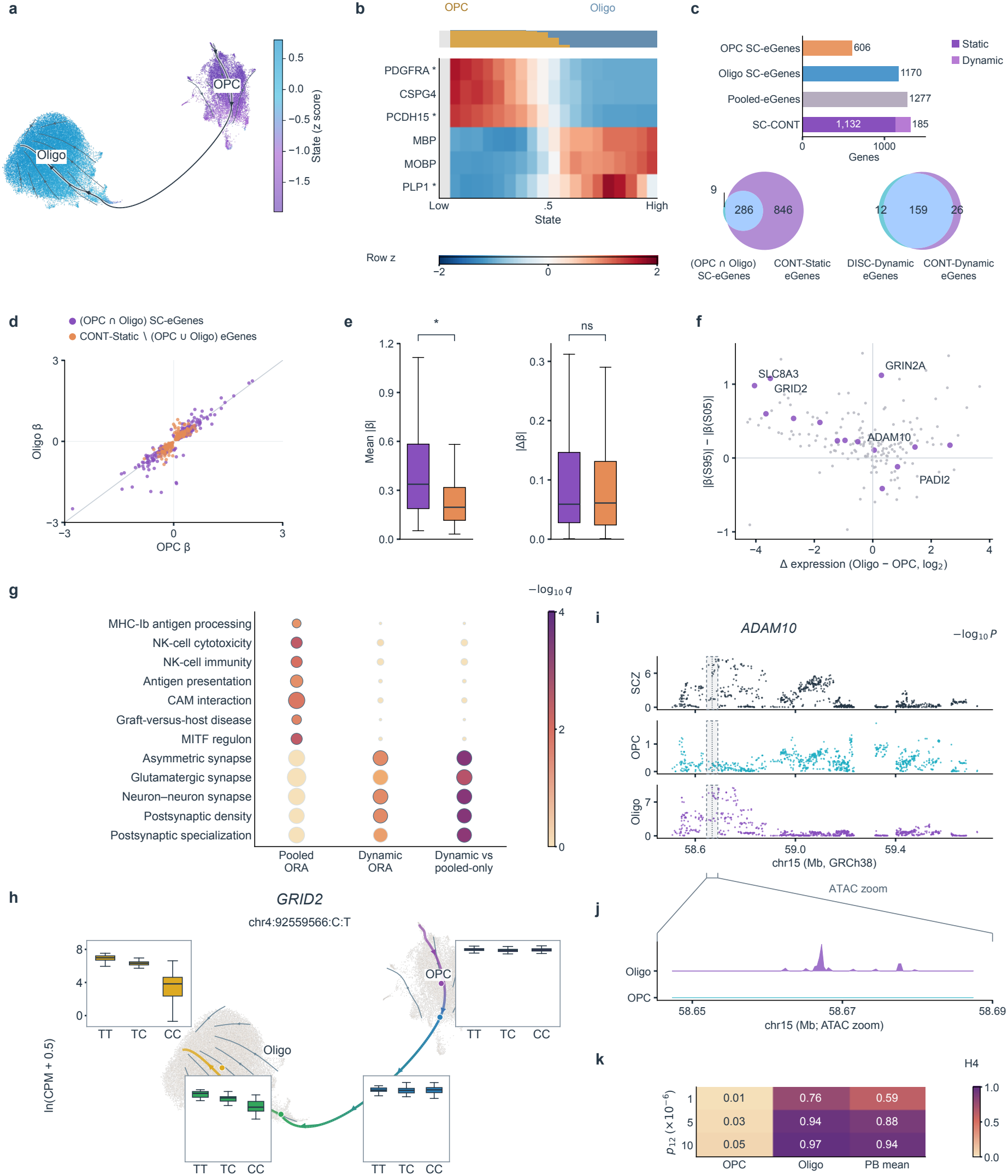
State-aware mapping reveals a synaptic regulatory program in the oligodendrocyte lineage. **a**,**b**, OPC–Oligo state map and donor-equal marker-expression profiles. Colours in b show within-gene z scores; the upper bar shows cell-type fractions. **c**, eGene discoveries and overlaps across mapping designs at BH *q* ≤ 0.05. Static and dynamic denote main-effect and interaction discoveries and can overlap. Dynamic overlaps compare binary SC-DISC and continuous SC-CONT analyses. **d**,**e**, Same-variant effects for SC-CONT static eGenes detected by both SC-SEP scans (*n* = 272) or neither (*n* = 155). Mean absolute effects and between-type differences use two-sided Mann–Whitney tests. **f**, Oligo-minus-OPC expression differences versus changes in absolute genetic effects between the fifth and 95th state percentiles; purple highlights 14 synaptic-theme genes. **g**, Functional enrichment and dynamic-versus-pooled-only comparisons. Bubble size shows gene counts, colour shows −log_10_(*q*), and outlines mark *q <* 0.05. **h**, *GRID2* expression by C-allele dosage across four state intervals. **i–k**, *ADAM10* regional SCZ and PB eQTL associations, chromatin accessibility, and colocalization across three *p*_12_ priors. PB mean averages paired OPC/Oligo log-expression phenotypes. Boxes show medians, IQRs and 1.5-IQR whiskers. Asterisks in b mark trajectory-input genes. Coordinates: GRCh38.

### Single-cell eQTL mapping improves the resolution of disease-associated genetic regulation

To evaluate how single-cell eQTL mapping refines the prioritization of disease genes and cellular contexts, we integrated SC-SEP and matched pseudobulk (PB) eQTLs with GWAS of Alzheimer’s disease (AD), bipolar disorder (BIP), and schizophrenia (SCZ) across all 21 PFC cell types using matched variant sets and a common GWAS coverage criterion (PP.H4 ≥ 0.8; Methods). SC-SEP identified 152 supported gene–cell type–disease–locus colocalization units compared with 142 for PB, with 91 units shared between methods (Fig. 3a). SC-SEP uncovered 61 distinct units missed by PB, contributing 25 newly prioritized genes and 14 additional disease loci and expanding the combined colocalization catalog by 43.0% beyond PB alone.

SC-SEP colocalization support also extended well beyond the 91 strictly shared units. Among the 51 PB-only units, 20 (39.2%) exhibited near-threshold SC-SEP support with PP.H4 between 0.70 and 0.80, including 14 (27.5%) between 0.75 and 0.80 (such as *WBP2NL*–SCZ in astrocytes, SC/PB PP.H4 = 0.797/0.831, and *TRANK1* –SCZ in L5 IT neurons, 0.796/0.914). Overall, 111 of the 142 PB-positive units (78.2%) achieved SC-SEP PP.H4 ≥ 0.70, indicating that a substantial subset of PB-only classifications reflected modest differences near the prespecified 0.80 threshold rather than absent single-cell signal.

The expanded colocalization map spanned 30 SCZ, nine AD, and seven BIP loci across excitatory, inhibitory, and glial/immune populations (Fig. 3b). Cell-type-resolved profiles further revealed distinct patterns of regulatory support across the PFC (Fig. 3c). For example, SCZ-associated signals at *LRRC37A* and *FAM120AOS* extended across multiple cell types, with support in 15 and ten populations, respectively. Other associations highlighted more restricted cellular contexts, including *PICALM* in microglia at an AD locus, where both SC-SEP and PB showed strong colocalization support.

The additional SC-SEP discoveries expanded the colocalization catalog at three levels: 19 units identified additional disease loci, 13 added gene assignments at loci already represented by PB, and 29 extended existing disease–gene associations to additional cellular contexts (Fig. 3d). Representative loci illustrate these complementary contributions. SC-SEP linked *NMRAL1* expression in astrocytes to SCZ at rs8048039, with stronger colocalization support than PB (H4 = 0.888 versus 0.420; Fig. 3e). At the AD-associated *JAZF1* locus, SC-SEP identified additional colocalization of *JAZF1-AS1* in Lamp5, L5–6 NP, L6b, and OPC populations, with H4 reaching 0.852 versus 0.544 for PB in Lamp5 cells (Fig. 3f). For *CERS5*, SC-SEP extended the SCZ-associated cellular profile to L6b, L6 CT, and L5–6 NP neurons, with H4 = 0.872 versus 0.475 in L6b (Fig. 3g).

Supporting the biological validity of these SC-SEP-specific calls, 19 of the 61 units, spanning 12 disease–gene pairs, replicated disease–gene associations reported in prior brain eQTL studies, with 14 also matching at the broad cell-class level (Supplementary Fig. 5). Examples include *NMRAL1* –SCZ in astrocytes (reported by Fujita et al. (2024) at the same GWAS lead variant) and *TYW5* –SCZ in excitatory neurons (reported by Bryois et al. (2022)), showing that single-cell count modeling rescues reproducible disease-relevant regulatory signals missed by matched pseudobulk analysis.

**Figure 5.**
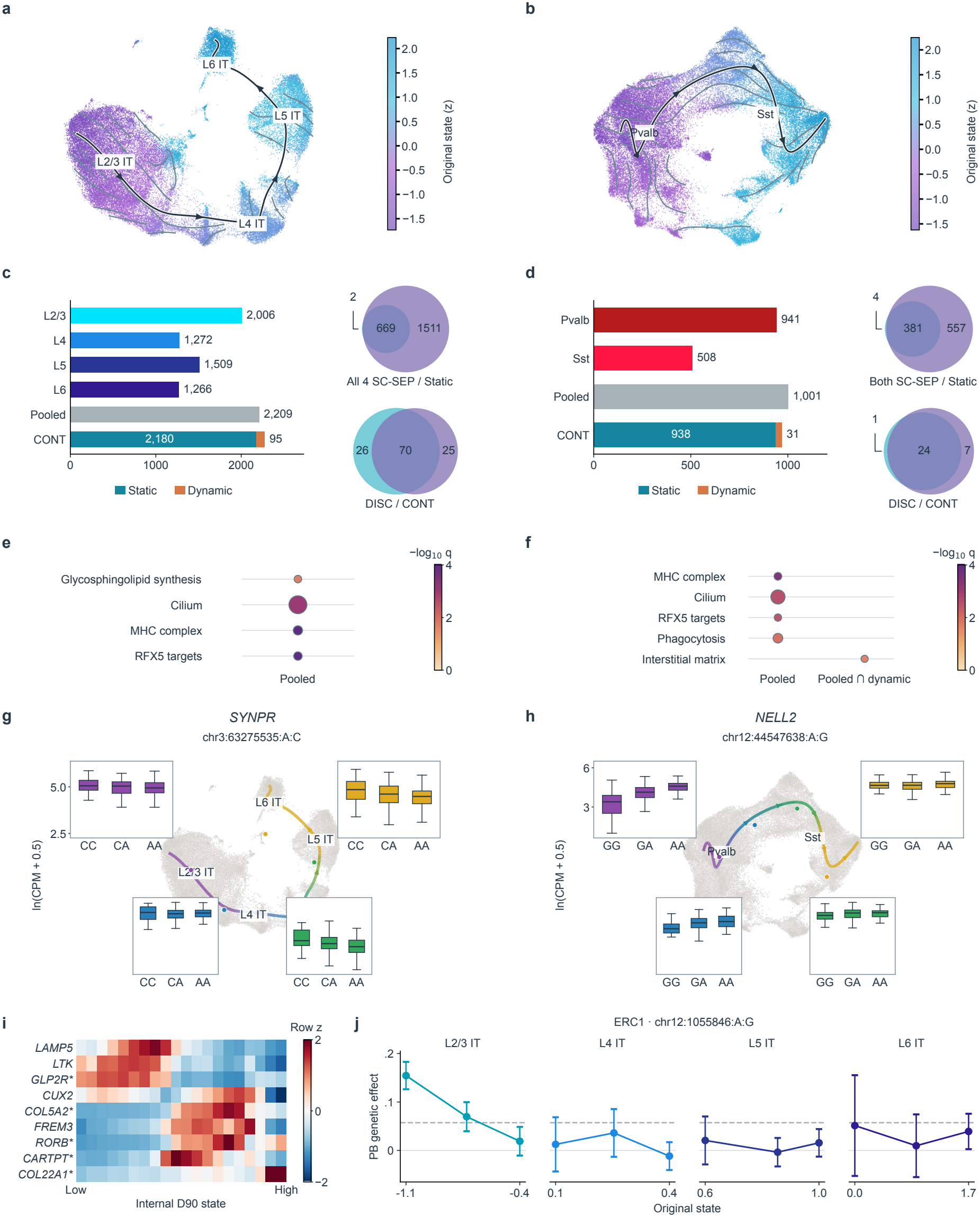
State-aware mapping resolves genetic effect variation across and within neuronal subclasses. **a**,**b**, IT and Pvalb–Sst state maps. **c**,**d**, eGene discoveries and overlaps across mapping designs at BH *q* ≤ 0.05. Upper Venn diagrams compare SC-CONT static eGenes with discoveries shared across constituent cell types; lower diagrams compare SC-DISC and SC-CONT dynamic eGenes. SC-DISC uses ordered coding for IT subclasses and binary coding for Pvalb–Sst. **e**,**f**, Selected functional enrichments of pooled eGenes; the interstitial-matrix annotation uses the pooled–dynamic intersection. Bubble size shows gene counts and colour shows −log_10_(*q*). **g**,**h**, Genotype-stratified *SYNPR* and *NELL2* expression across four intervals spanning the donor-weighted fifth–95th state percentiles. Boxes show donor ln(CPM + 0.5) medians, IQRs and 1.5-IQR whiskers. **i**, Donor-equal marker expression along a separately inferred within-L2/3 IT coordinate, standardized within genes; asterisks mark trajectory-input genes. **j**, *ERC1* A-allele effects across three intervals of the original IT coordinate within each subclass. Points and error bars show PB estimates and HC3-based 95% confidence intervals.

### State-dependent genetic mapping across cellular continua

Building on the modular sharing patterns observed across PFC populations (Fig. 2j), we applied CARVE’s continuous (SC-CONT) and discrete (SC-DISC) state models to three distinct biological continua: the intratelencephalic (IT) laminar continuum, the Pvalb–Sst interneuron axis, and the oligodendrocyte differentiation trajectory (OPC to mature Oligo). Together, these three systems span cortical laminar organization, interneuron phenotypic proximity, and glial lineage maturation.

Extensive simulations confirmed well-calibrated type I error for both static and dynamic tests across all three continua under Poisson and overdispersed negative-binomial sampling, as well as across five challenging dynamic-test null scenarios including nonlinear state mean expression and donor-specific random state slopes (Supplementary Figs. 6–9). At a simulated interaction slope of *γ* = 0.15 under negative-binomial counts, SC-CONT achieved 87.9% to 97.1% power to detect continuous genotype-by-state effects across the three contexts (Supplementary Fig. 10).

**Figure 6.**
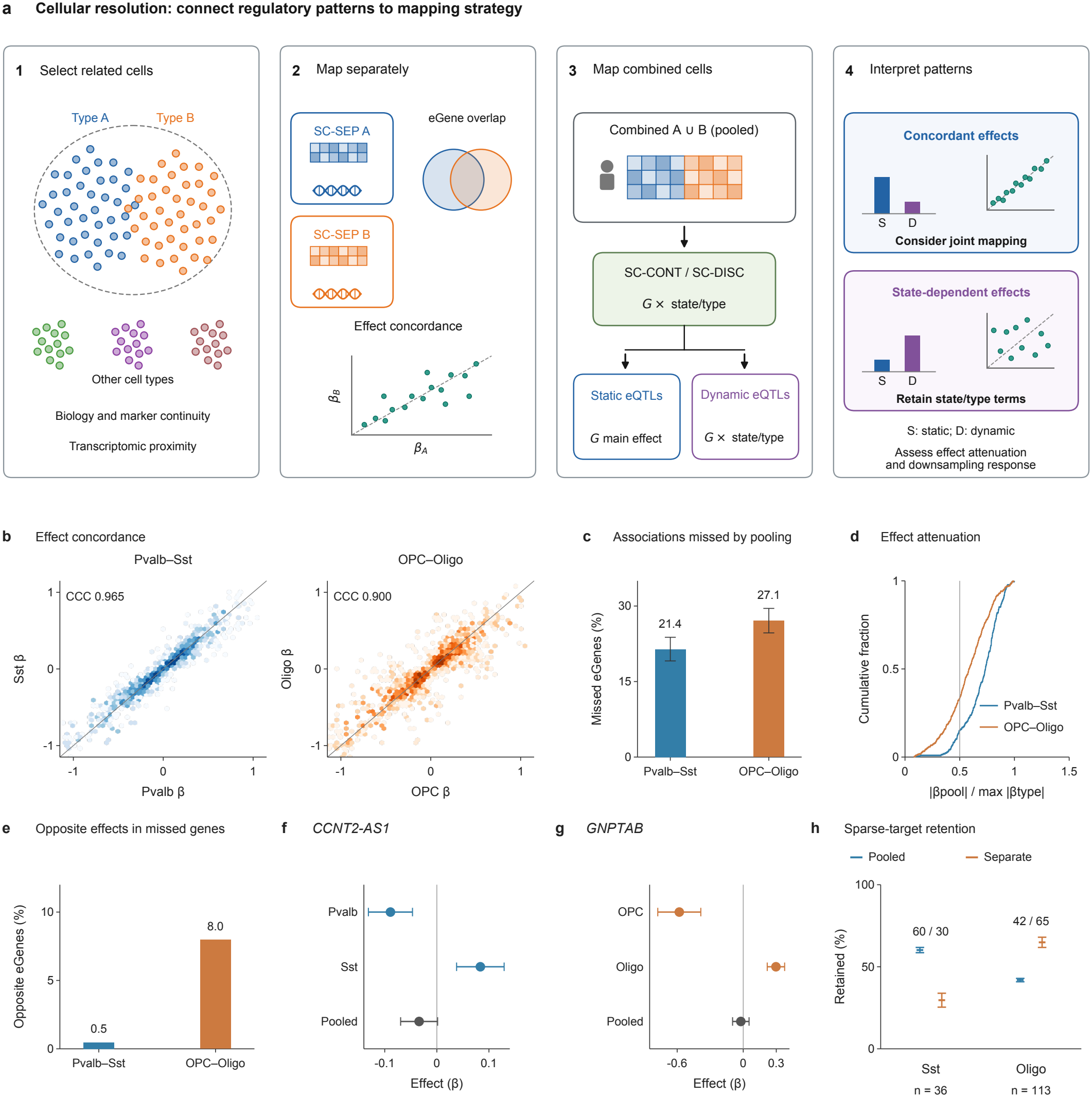
Genetic effect concordance and cellular sampling inform eQTL mapping resolution. **a**, Framework integrating separate mapping, effect concordance and state-dependent analysis. **b**, Allele-aligned effects for 432 matched genes and 1,394 variant–gene records in Pvalb–Sst and OPC–Oligo. Shading and concordance correlation coefficients (CCC) use equal total weight per gene. **c**, Percentage of SC-SEP eGenes outside the SC-POOLED discovery set; error bars show 95% chromosome-block bootstrap intervals. **d**, Cumulative distributions of pooled-to-stronger-cell-type effect ratios, *r* = |*β*_pooled_| */* max(|*β*_*A*_|, |*β*_*B*_| ), among SC-SEP-only eGenes. Each gene contributes its median across aligned variants. **e**, Proportions with opposite effects supported by 95% confidence intervals excluding zero in both cell types. **f**,**g**, Separate and pooled effects at *CCNT2-AS1* and *GNPTAB*; points and whiskers show *β* ± 1.96 SE. **h**, Association retention after retaining 20% of target cells within donor while preserving the related population. Reference sets comprise full-data target-cell eGenes in selected panels (Sst, *n* = 36; Oligo, *n* = 113). Values show mean ± SD across three subsamples using the original detection thresholds.

### State-aware genetic mapping reveals a synaptic regulatory program in the oligodendrocyte lineage

To resolve genetic regulation across glial maturation, we applied SC-CONT to oligodendrocyte precursor cells (OPCs) and mature oligodendrocytes (Oligo) along a Slingshot-inferred differentiation coordinate. Canonical markers confirmed the trajectory orientation: *PDGFRA, CSPG4*, and *PCDH15* peaked in OPC-enriched states, whereas *MBP, MOBP*, and *PLP1* rose toward mature Oligo states (Fig. 4a,b). SC-CONT identified 1,132 static and 185 dynamic eGenes (133 overlapping; Fig. 4c), recovering 96.9% (286 of 295) of eGenes shared between separate OPC and Oligo SC-SEP scans, with donor-paired pseudobulk analyses corroborating 99.5% directional concordance for dynamic effects (Supplementary Fig. 11).

Pooling OPCs and Oligos within SC-CONT substantially increased power to rescue weaker shared genetic effects missed by separate cell-type mapping. Specifically, SC-CONT static eGenes undetected in either SC-SEP scan (*n* = 155) had markedly smaller median absolute effect sizes than those detected in both separate scans (*n* = 272; 0.196 versus 0.337; *P* = 6.38 × 10^−13^), yet showed no greater OPC–Oligo effect divergence (*P* = 0.584; Fig. 4d,e). Thus, state-aware pooled modeling captures genuine low-magnitude genetic effects shared across the lineage while simultaneously isolating state-varying regulation.

Functional enrichment uncovered a striking biological divergence between pooled and dynamic regulatory programs (Fig. 4g). Whereas pooled eGenes were enriched for immune and cell-adhesion pathways, dynamic eGenes were specifically enriched for asymmetric synapse, neuron–neuron synapse, and postsynaptic density annotations (BH *q* = 0.0295), showing up to 12-fold enrichment over pooled-only eGenes for asymmetric synapse. Four synaptic structural annotations converged on 14 dynamic eGenes including *GRID2* and *ADAM10* (Supplementary Fig. 12). Because OPCs are the only CNS glial cells known to receive direct glutamatergic and GABAergic synaptic input from neurons, and these neuron–OPC synapses are actively remodeled as OPCs mature into myelinating oligodendrocytes (Bergles et al., 2000; Lin and Bergles, 2004; Kukley et al., 2010), this enrichment directly links state-dependent genetic regulation to lineage-specific synaptic remodeling.

Across this continuum, genetic effect magnitude frequently decoupled from mean expression level (Fig. 4f). Twelve of the 14 synaptic dynamic eGenes displayed larger absolute genetic effects toward mature Oligo states despite diverging expression trends. *GRID2* exemplifies this decoupling: its expression dropped by 3.51 log_2_ units from OPCs to Oligos, yet the absolute effect of the C allele at chr4:92,559,566 surged from 0.018 to 1.097 (log-rate scale) between the 5th and 95th state percentiles, producing clear allelic separation in mature states (Fig. 4h).

*ADAM10* further anchors this dynamic synaptic program to a schizophrenia-associated regulatory switch during oligodendrocyte maturation. While regional GWAS colocalization was strong in mature Oligos (PP.H4 = 0.969) and absent in OPCs (PP.H4 = 0.049 at *p*_12_ = 10^−5^), an equal-weight OPC–Oligo pooled mean also retained high colocalization (PP.H4 = 0.936; Fig. 4i,k), demonstrating that naive pooling detects the disease signal while obscuring its cellular stage of action. Resolving this locus across states and intersecting with public brain multiome datasets revealed that the lead-variant region overlaps an Oligo-specific accessible chromatin peak conserved across three independent cohorts, whereas the *ADAM10* promoter remains accessible in both cell types (Fig. 4j and Supplementary Fig. 13). Together, state-aware mapping and chromatin profiling pinpoint a maturation-activated, Oligo-specific enhancer context for *ADAM10* regulation at a schizophrenia risk locus.

### State-aware mapping reveals genetic effect variation across and within neuronal subclasses

We next applied SC-CONT across intratelencephalic (IT) excitatory neurons spanning layers 2/3, 4, 5, and 6, and across Pvalb–Sst inhibitory interneurons (Fig. 5a,b). SC-CONT detected 2,180 static and 95 dynamic eGenes across IT neurons, versus 938 static and 31 dynamic eGenes across Pvalb–Sst interneurons (Fig. 5c,d).

Enriched pathways and individual loci reflected lineage-specific biology across both neuronal axes. Pooled IT eGenes were enriched for glycosphingolipid biosynthesis (six genes, *q* = 0.0195; Fig. 5e and Supplementary Fig. 14), with loci such as *SYNPR* displaying shifting allelic effects across laminar intervals (Fig. 5g). In Pvalb–Sst interneurons, genes shared between pooled and dynamic eGenes were enriched for interstitial-matrix components (*NELL2, COL24A1, COL6A1*, and *PXDNL*; *q* = 0.0232; Fig. 5f and Supplementary Fig. 14). Mirroring the expression–effect decoupling seen in oligodendrocytes, *NELL2* showed a far stronger A-allele effect in Pvalb than in Sst neurons (*β* = 0.543 versus 0.073 across 279 matched donors) despite higher mean expression in Sst (Fig. 5h).

Crucially, continuous state modeling also captured regulatory variation occurring *within* a single annotated neuronal subclass. In L2/3 IT neurons, canonical laminar markers varied smoothly along a separately inferred within-subclass coordinate, demonstrating substantial internal transcriptional structure (Fig. 5i). Examining *ERC1* across three intervals of the original IT coordinate restricted to L2/3 IT neurons revealed a sharp monotonic decline in the A-allele effect from *β* = 0.155 to 0.070 and 0.019 (Fig. 5j), with a paired high-versus-low interval difference of −0.133 across 335 donors (95% CI, −0.168 to −0.099; BH *q* = 9.17 × 10^−12^). Thus, continuous state mapping resolves fine-grained genetic regulation that discrete cell-type labels cannot separate.

At the same time, the nearly sixfold difference in dynamic eGene yield between Pvalb–Sst (31) and OPC–Oligo (185) raised a practical question: how should cross-cell-type genetic concordance and state dependence guide whether related cell types are merged or kept separate?

### Genetic effect concordance and state dependence guide cell-type resolution

Beyond mapping regulatory variants, genetic effect sharing and state dependence provide a quantitative basis for carving related cell populations into optimal cell-type resolutions. We formalized a diagnostic strategy integrating separate cell-type mapping, cross-cell-type effect concordance, and state-dependent modeling to evaluate whether related cell types should be merged under a shared genetic effect, mapped separately, or modeled with explicit genotype-by-state interactions (Fig. 6a). To perform a controlled two-population comparison spanning divergent dynamic eGene yields, we applied this framework to Pvalb–Sst interneurons and the OPC–Oligo lineage.

Genetic effect concordance strongly governed the fidelity of cell-type pooling. Across the same 432 matched genes and allele-aligned variant–gene pairs, Pvalb and Sst showed markedly higher effect concordance than OPCs and Oligos (concordance correlation coefficient, CCC = 0.965 versus 0.900; Fig. 6b). Consistent with this higher concordance, pooling preserved 78.6% of separate-scan eGenes in Pvalb–Sst (missing 21.4%), whereas pooling OPCs and Oligos missed 27.1% of separate discoveries (Fig. 6c). Among SC-SEP-only eGenes with comparable estimates, pooled effect magnitudes also suffered sharper attenuation in OPC–Oligo than in Pvalb–Sst (median ratio of pooled to stronger cell-type effect magnitude, 0.584 versus 0.735; Fig. 6d).

Opposing genetic effects accounted directly for severe signal cancellation under naive pooling. Among SC-SEP-only eGenes with comparable estimates, opposite-direction effects supported in both cell types were 16-fold more frequent in OPC–Oligo than in Pvalb–Sst (8.0% versus 0.5%; Fig. 6e). *GNPTAB* and *CCNT2-AS1* exemplify this cancellation (Fig. 6f,g). At *GNPTAB*, opposing effects in OPCs (*β* = −0.581) and Oligos (*β* = 0.297) collapsed into a near-zero pooled estimate (*β* = −0.022), and *CCNT2-AS1* showed analogous attenuation between Pvalb and Sst. Importantly, SC-CONT recovered both loci as dynamic eGenes, resolving opposing regulatory directions without forfeiting a unified model.

Target-cell downsampling revealed how cellular abundance interacts with regulatory concordance to determine whether pooling helps or hurts discovery (Fig. 6h). Retaining 20% of target cells per donor while keeping the partner population fully sampled produced opposite outcomes in the two pairs. For the highly concordant Sst population, borrowing strength from Pvalb via SC-POOLED more than doubled eGene retention over separate mapping (60.2% versus 29.6%). For the more divergent Oligo population, however, separate mapping substantially outperformed pooling (64.9% versus 41.9%). Thus, merging concordant cell types boosts statistical power under sparse sampling, whereas maintaining separate or state-aware resolution is essential when regulatory architectures diverge.

### Similar expression profiles coexist with distinct genetic regulatory architectures

Single-cell clustering workflows typically decide whether to merge or split cell populations based on transcriptomic similarity alone. We therefore asked whether the higher genetic concordance of Pvalb–Sst relative to OPC–Oligo simply reflected greater transcriptional proximity, by comparing the two pairs across gene sets matched for nearly identical expression profiles. Across 267 expression-matched genes, mean expression profiles were equally correlated within Pvalb–Sst and within OPC–Oligo (Spearman *ρ* = 0.993 and 0.989, respectively; Fig. 7a). Yet when quantifying genetic sharing via multivariate adaptive shrinkage as the posterior probability of same-direction effects within twofold magnitude (Methods), Pvalb–Sst showed significantly higher genetic sharing than OPC–Oligo (0.983 versus 0.927; difference, 5.54 percentage points; 95% chromosome-bootstrap CI, 3.45–7.68; *P* = 8.30 × 10^−5^, chromosome sign-flip test). This gap persisted under stricter expression matching (Δ*E* ≤ 0.25) as well as in housekeeping and endosomal gene sets (Fig. 7a), proving that closely matched transcriptomes can mask divergent genetic regulatory architectures.

**Figure 7.**
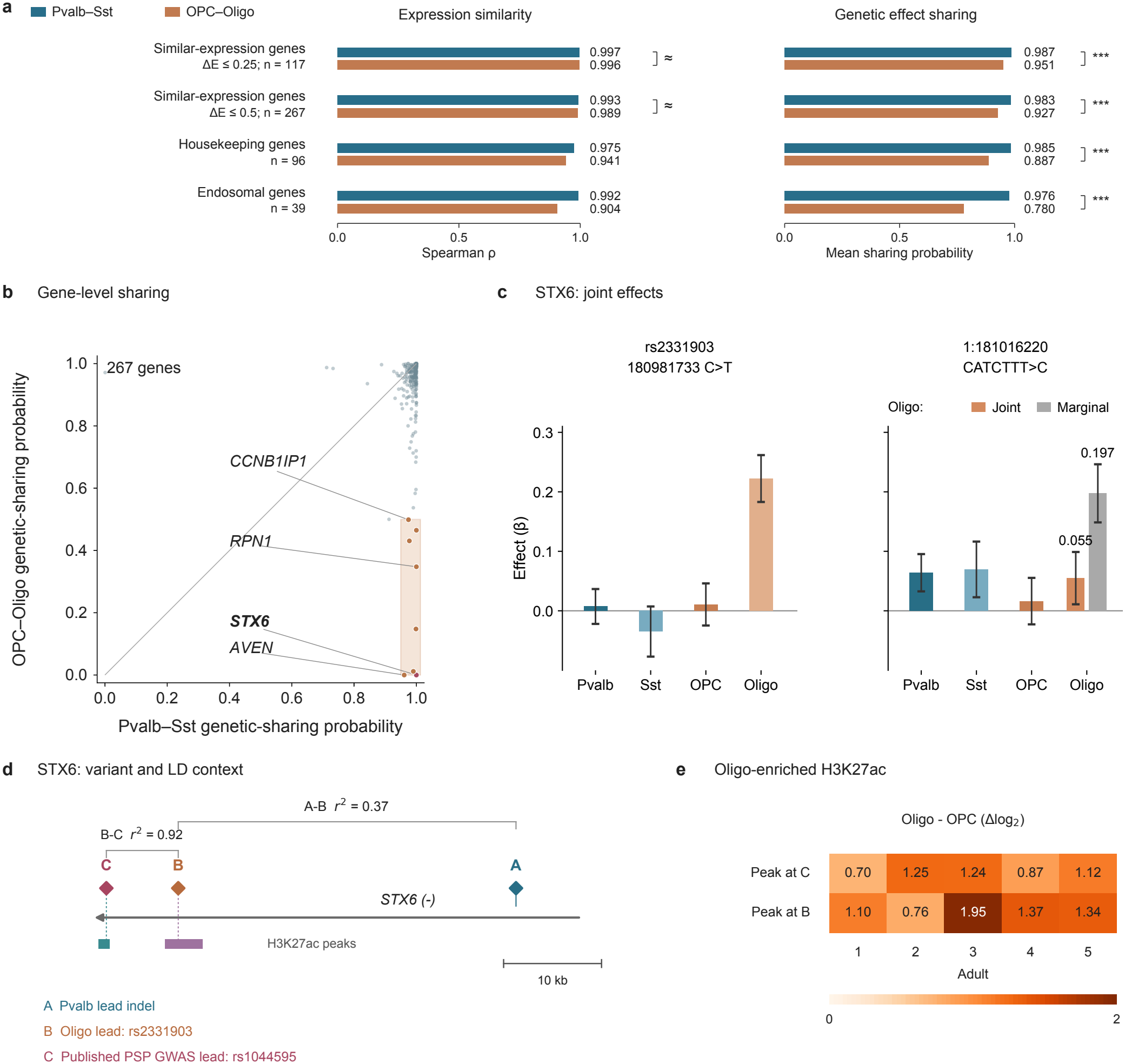
Similar expression profiles coexist with distinct genetic regulatory architectures. **a**, Expression similarity and genetic sharing across expression-matched, housekeeping and endosomal gene sets. Δ*E* denotes the absolute within-pair difference in mean log_2_(CPM + 0.5) expression. Expression similarity uses Spearman correlation in 283 paired Pvalb–Sst and 305 paired OPC–Oligo donors. Genetic sharing is the posterior probability of same-direction effects differing by at most twofold (Urbut et al., 2019), averaged within genes and then equally across genes. ≈ denotes donor-bootstrap support for |Δ*ρ*| *<* 0.01; ***, *P <* 0.001, exact chromosome sign-flip tests. **b**, Sharing probabilities for 267 expression-matched genes; shading identifies eight genes with Pvalb–Sst sharing ≥0.95 and OPC–Oligo sharing ≤0.5. **c**, Joint *STX6* effects of rs2331903 and the Pvalb lead indel across four cell types. The grey bar shows the marginal Oligo indel effect; error bars indicate ±1.96 SE. **d**, Variant positions, LD in 264 common donors and H3K27ac peaks at *STX6*. **e**, Normalized H3K27ac differences, mature Oligo minus OPC, across five paired adult donors. GWAS and chromatin sources: Farrell et al. (2024) and Kozlenkov et al. (2024).

Gene-level sharing profiles pinpointed *RPN1* and *STX6* among loci with high genetic sharing in Pvalb–Sst but sharply reduced sharing in OPC–Oligo (Fig. 7b). At *STX6*, conditioning simultaneously on the Oligo lead SNP rs2331903 and the Pvalb lead indel chr1:181016220:CATCTTT>C across all four cell types revealed distinct variant-level regulatory drivers (Fig. 7c). The SNP rs2331903 exerted a strong Oligo-specific effect (*β* = 0.222) with negligible effects in Pvalb, Sst, and OPCs. Conversely, the Pvalb lead indel maintained consistent positive effects in Pvalb and Sst (*β* = 0.064 and 0.070), whereas its strong marginal signal in Oligos (*β* = 0.197) dropped to 0.055 once conditioned on rs2331903.

Linkage disequilibrium and epigenomic profiling confirmed this cell-type-specific regulatory architecture. The Pvalb lead indel was in moderate LD with rs2331903 (*r*^2^ = 0.37; Fig. 7d), explaining its attenuated conditional signal in Oligos, while rs2331903 was in strong LD with the published progressive supranuclear palsy (PSP) GWAS lead variant rs1044595 (Farrell et al., 2024) (*r*^2^ = 0.92). Moreover, two independent H3K27ac peaks overlapping rs2331903 and rs1044595 displayed consistently higher chromatin activity in mature Oligos than in OPCs across all five paired adult human brain donors (Kozlenkov et al., 2024; Fig. 7e). Together, the *STX6* locus demonstrates how cell-type-specific enhancer activation can generate distinct disease-relevant genetic regulation even when steady-state gene expression remains nearly identical across related cell types.

## Discussion

A foundational question in single-cell genomics is how to define appropriate cell-type resolution when populations form continuous biological gradients rather than discrete islands. Through CARVE, we demonstrate that regulatory genetics offers a principled, quantitative perspective for guiding cell-type resolution decisions. Cross-cell-type genetic effect concordance measures the coherence of underlying regulatory programs, while signal attenuation and opposing allelic effects expose when naive pooling erases cell-type-specific biology. Cellular abundance further shapes this trade-off: pooling concordant cell types substantially rescues eQTL discovery under sparse sampling, whereas preserving separate or state-aware models is critical when genetic regulation diverges across closely related states. Rather than treating cell-type granularity solely as an upstream clustering choice, our findings show that eQTL architecture can actively inform how complex tissues should be carved into biologically meaningful cell populations.

State-aware single-cell mapping also uncovers regulatory biology that remains hidden under discrete pseudobulk analyses. Across oligodendrocyte differentiation, dynamic eGenes converge on synaptic structural genes actively remodeled as neuron-receiving OPCs mature into myelinating oligodendrocytes, linking lineage-specific regulatory switching to schizophrenia risk at *ADAM10*. Across neuronal populations, genetic effects vary both across laminar subclasses and continuously within L2/3 IT neurons, proving that regulatory gradients extend inside conventional cell-type labels. Equally important is our finding that transcriptional similarity and genetic regulatory similarity represent distinct axes of cellular organization: cell pairs with virtually identical expression similarity (Pvalb–Sst versus OPC–Oligo) can exhibit markedly different genetic sharing driven by cell-type-specific enhancer usage, as seen at the PSP-associated *STX6* locus. Transcriptomic proximity alone is therefore insufficient to predict whether two populations share genetic regulation.

A particularly compelling future extension of CARVE lies in spatial transcriptomics. Because CARVE models genetic regulation along any cell-level continuous coordinate, the expression-derived state axis can be directly replaced by physical geometric coordinates, such as cortical laminar depth across layers L1 to L6 or radial distance to anatomical and pathological niches. As population-scale spatial transcriptomics cohorts emerge, a central analytical challenge will be deciding whether cells distributed along a spatial gradient should be pooled into broader anatomical zones or partitioned along physical axes. CARVE’s mixed-effects interaction framework and resolution-diagnostic metrics transfer naturally to these spatial coordinates, enabling direct mapping of spatially varying eQTLs and data-driven partitioning of tissue microenvironments. More broadly, extending CARVE to nonlinear genotype-by-state interactions, multi-dimensional latent embeddings, perturbation-response axes, rare or transient populations, and trans-regulatory effects will further illuminate how genetic variation shapes transcriptional dynamics across development, immunity, and disease.

## Methods

### Data sources and preprocessing

We analyzed adult human prefrontal cortex single-nucleus RNA-sequencing data from brainSCOPE (Emani et al., 2024), with matched donor genotypes across 21 annotated cell types. The source resource profiled approximately 2.8 million nuclei from 388 adult dorsolateral prefrontal cortex samples. The number of donors in each matched cell-type analysis is shown in Supplementary Fig. 1. Cell-level counts, donor identifiers and genotype records were aligned before association testing. CARVE used raw UMI counts as the expression response. Cellular UMI library sizes were calculated over a common set of 31,494 genes, providing a consistent normalization basis across separately and jointly analyzed populations.

Fixed-effect covariates for the matched cell-type analyses included cohort, biological sex, age, harmonized diagnosis, five genotype principal components and five expression principal components. Expression principal components were calculated from library-size-normalized, log-transformed expression within each analyzed population. Joint analyses used principal components recomputed from the corresponding pooled cells. Donor-level covariates were assigned to each donor’s cells.

Cis variants were defined within 1 Mb of each gene’s transcription start site. Variant eligibility required a minor allele frequency of at least 0.05, a minor allele count of at least 10 and at least five minor-allele carriers in the analyzed donor set. Gene eligibility incorporated donor-level expression, genomic annotation and available cis-variant support. Matched SC-SEP and pseudobulk analyses used the same donors, gene-testing universe and cis-variant sets within each cell type.

### Single-cell Poisson mixed-effects model

CARVE maps genetic effects directly from cell-level counts while accounting for dependence among cells from the same donor. For each gene, let *Y*_*id*_ denote its UMI count in cell *i* from donor *d, L*_*id*_ the cellular UMI library size and *G*_*d*_ the tested variant’s counted-allele dosage. We specified

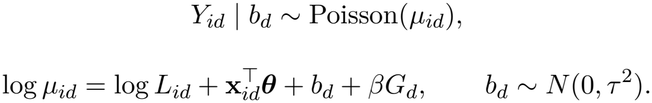

The log library size, log *L*_*id*_, enters as an offset, **x**_*id*_ contains fixed-effect covariates, and the donor random intercept captures within-donor dependence. Model coefficients and the donor-effect variance are gene-specific.

SC-SEP fits this model independently within each cell type using its eligible donors. SC-POOLED merges related cell types into a single group under a common genotype coefficient, using donors represented among the retained pooled cells. Its mean design comprises the demographic, cohort, diagnosis and genotype-PC covariates together with pooled expression PCs. SC-CONT can be applied within an individual cell type or across merged related cell types by adding a continuous state mean and a genotype-by-state interaction. In the merged populations analyzed here, SC-DISC instead adds a discrete state mean and its corresponding genetic interaction (Fig. 1).

### Working-REML estimation and batched score computation

CARVE fits a genotype-free single-cell working model once for each gene and analysis design, then constructs reusable donor-level summaries for score and information calculations. These summaries aggregate weighted residuals, covariate projections and state-dependent cross-products, enabling batched cis-variant testing and donor-genotype permutations from the same fitted working model.

The genotype-free model contains the covariates and state mean terms specified for each analysis. Iterative linearization produces the working response and weights

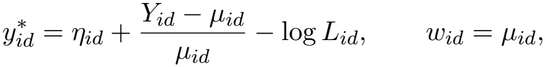

where *η*_*id*_ = log *µ*_*id*_. Fixed effects, donor effects and the donor variance are updated through the corresponding Gaussian working model, using restricted maximum likelihood for the variance update. The working covariance is

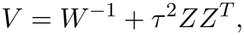

where *W* = diag(*w*) and *Z* is the cell-by-donor membership matrix. Variance optimization includes the boundary *τ* ^2^ = 0.

For nuisance design matrix *X*, define the covariate-adjusted precision operator

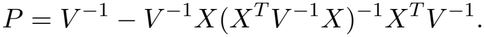

For a variant-specific genetic design matrix *M*, the working score vector and information matrix are

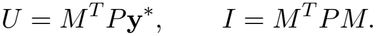

Because genotype is constant across a donor’s cells, these expressions can be evaluated from donor-level summaries using batched matrix operations. Cell-level computation is concentrated in model fitting and summary construction; variant scanning and permutation testing reuse the resulting quantities. Single-coefficient models use donor-block whitening and QR projection for stable covariate adjustment.

### Cellular state construction

We constructed continuous coordinates for IT neurons spanning layers 2/3, 4, 5 and 6, Pvalb–Sst interneurons, and OPC–Oligo populations. State construction used expression and cellular annotations before genetic association testing.

A prespecified group-level filter removed reproducible low-UMI or donor-concentrated groups. Exclusion required either at least 50% low-UMI cells or a largest-donor fraction of at least 10% combined with a largest-cell-type fraction of at most 75%. Low UMI was defined relative to the original cohort-by-cell-type tenth-percentile reference. The criterion had to recur in matched seeded partitions with Jaccard overlap ≥ 0.70. Identified duplicate records were removed from OPC–Oligo inputs.

Within each retained population, common-feature counts were normalized to 10,000 per cell and log-transformed. We selected 2,000 highly variable genes, computed 50 principal components and applied cohort-level Harmony correction (Korsunsky et al., 2019). Slingshot trajectories (Street et al., 2018) were fitted in the corrected 50-dimensional space using reference subsets of 50,000 IT cells and 10,000 cells for each of Pvalb–Sst and OPC–Oligo. Supplied roots and endpoints were L2/3 IT and L6 IT, Pvalb and Sst, and OPC and Oligo, respectively.

All retained cells were projected onto the fitted curves to obtain arclength coordinates. Each coordinate was centered and scaled with equal total weight per donor, yielding the fixed state *C*_*id*_ used for genetic mapping. UMAP (McInnes et al., 2018) and PHATE (Moon et al., 2019) embeddings were used for visualization.

A separately inferred within-L2/3 IT coordinate characterized marker-expression variation within that subclass (Fig. 5i). The ERC1 interval analysis used the original IT coordinate restricted to L2/3 IT neurons (Fig. 5j).

### State-dependent genetic models

SC-CONT represents cellular state using the continuous coordinate *C*_*id*_:

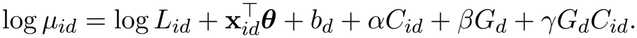

The genotype effect at state *C* is

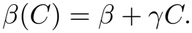

Here, *β* is the genetic effect at the reference state *C* = 0, and *γ* measures its change per unit of the standardized state coordinate. The genotype-free working model includes the linear state mean.

SC-DISC encodes cellular identity using a discrete cell-type coordinate *D*_*id*_:

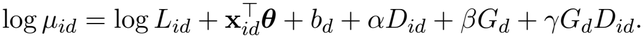

Pvalb–Sst and OPC–Oligo analyses used binary contrasts of −0.5 and 0.5. IT subclasses were assigned ordered values of −1.5, −0.5, 0.5 and 1.5 for L2/3, L4, L5 and L6 IT, respectively. The genotype effect is *β*(*D*) = *β* + *γD*, where *β* represents the effect at the coding origin and *γ* captures the between-population difference or trend across ordered subclasses. Continuous and discrete designs were fitted separately with their corresponding state means.

### Association testing, eGene discovery and effect estimation

State-dependent analyses tested the genotype main-effect component conditional on the interaction component and the interaction component conditional on the genotype main effect. Partitioning the working score and information into tested block *A* and conditioning block *B*, we calculated

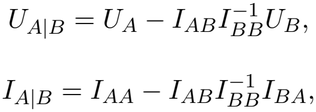

and

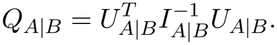

These conditional statistics are calculated algebraically from the shared gene-specific working model. Main-effect and interaction tests each have one degree of freedom in the SC-CONT and SC-DISC analyses presented here.

For SC-SEP, variant-level score statistics were evaluated against a one-degree-of-freedom chi-squared distribution. Cis-variant *P* values were combined using equal-weight ACAT (Liu et al., 2019), followed by Benjamini–Hochberg correction (Benjamini and Hochberg, 1995) within each cell type.

SC-POOLED, SC-CONT and SC-DISC used the maximum score statistic across each gene’s cis variants for gene-level testing. Complete cis-genotype vectors were jointly permuted across donors, preserving correlation among variants. An initial 499-permutation screen selected combinations with coarse *P* ≤ 0.10 for refinement. Refinement stopped at 20 exceedances or the permutation maximum: 20,000 for SC-POOLED, 9,999 for state-model main-effect tests and 20,000 for interaction tests. At exceedance stopping, *P* = 20*/B*_stop_; at the maximum, *P* = (*E* + 1)*/*(*B*_max_ + 1), where *E* is the exceedance count. Combinations outside the refinement gate received *P* = 1.

Benjamini–Hochberg correction was applied separately to each population, model and tested component across its prespecified gene family. An eGene was defined by gene-level *q* ≤ 0.05, and its lead cis variant maximized the corresponding score statistic. Static and dynamic eGenes denote significant main-effect and interaction components, respectively, and can overlap. Discovery totals across cell types count gene–cell-type pairs; unique-gene totals count each gene once.

Working genetic-effect estimates and their covariance were recovered as

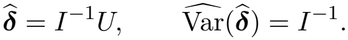

For SC-CONT, effect curves and uncertainty were calculated from the joint estimates of *β* and *γ*. Endpoint summaries used donor-equally weighted fifth and 95th state percentiles. Cross-population comparisons aligned the same variant and counted allele.

Targeted donor-level follow-ups used ln(CPM + 0.5) phenotypes and covariate-adjusted regression with HC3 standard errors. Within-subclass analyses divided the donor-weighted tenth-to-ninetieth percentile state range into three equal-width intervals and tested paired high-minus-low phenotypes in donors contributing at least 20 cells to each interval. Effect-magnitude comparisons used two-sided Mann–Whitney tests; paired expression comparisons used Wilcoxon signed-rank tests.

### Statistical validation and comparative evaluation

#### Statistical calibration and simulated detection

We assessed SC-SEP calibration using donor-genotype permutations and parametric Poisson null simulations in L5 IT, Sncg and endothelial cells. Genes were selected independently of association results within three expression tertiles, with 80 genes per tertile and 500 replicates per gene. Permutations retained observed expression and fitted null quantities. Parametric simulations generated fresh donor random intercepts and Poisson counts from fitted genotype-free models, followed by refitting CARVE. Calibration was evaluated using variant-level score-test and gene-level ACAT *P* values (Supplementary Figs. 2 and 3).

State-dependent tests were evaluated using complementary simulations retaining real donor, cell, state and cis-genotype structures. Generating scenarios included no genetic effect, constant genetic effects and state-dependent effects, with each test evaluated under its designated coefficient-block null. Additional dynamic-test settings included nonlinear state-dependent mean expression, genotype-independent cellular composition and donor-specific random state slopes. The nonlinear-mean experiment included the corresponding curvature in its fitted mean design.

Paired Poisson and NB2 simulations used identical expected means, with negative-binomial dispersion estimated from the corresponding expression template. All datasets were analyzed using the Poisson working-score framework. Continuous-interaction detection was evaluated at *γ* = 0.075 and 0.15, with 200 replicates per template and 199 whole-cis donor permutations per replicate. Rejection and detection rates were summarized at nominal gene-level *P* ≤ 0.05 (Supplementary Figs. 6–10).

#### Matched single-cell and pseudobulk comparisons

Pseudobulk counts and UMI library sizes were summed within donor and cell type. Expression was transformed as log(1 + CPM), residualized against the specified covariates and rank inverse-normal transformed for association testing. Nominal cis associations for pseudobulk were obtained with QTLtools (Delaneau et al., 2017). Both methods used ACAT aggregation and within-cell-type Benjamini–Hochberg correction over the full gene-testing family. Effect concordance was assessed at fixed pseudobulk lead variants after allele alignment. Pseudobulk effect estimates came from covariate-adjusted regression of log(1 + CPM); CARVE estimates were on the log-rate scale.

Cellular undersampling retained 50% or 75% of cells within each donor in L6 IT, Sst and astrocytes. Three paired random orderings were used, with each 50% sample nested within its corresponding 75% sample. Donor identities, full-data covariates, genes and cis variants were retained. CARVE null models were refitted to sampled cells, and pseudobulk counts and library sizes were recomputed. Multiple-testing correction used the original gene family. Retention was the fraction of each method’s full-data eGenes rediscovered after downsampling.

Cross-cell-type sharing was summarized using eGene Jaccard overlap and reciprocal eQTL support. Directional support was estimated from reference-cell-type lead associations using *π*_1_ with *λ* = 0.5; reciprocal support was the smaller directional estimate. Gene-detection breadth and exact gene–lead-variant recurrence were calculated separately. Distance and effect-magnitude comparisons used genes testable in all 21 cell types, summarized by each gene’s median across its detected cell types.

#### Evaluation of alternative cellular mapping resolutions

We compared mapping resolutions through matched genetic effects, discovery retention and responses to target-cell sparsity. Effect concordance was measured using the concordance correlation coefficient on allele-aligned estimates from the same variant–gene records. The matched Pvalb–Sst and OPC–Oligo panel contained 432 genes, with equal weights across genes and equal weights across markers within genes.

SC-SEP discoveries in either constituent population were compared with SC-POOLED discoveries over the common valid gene universe. Pooling attenuation was defined as the absolute pooled effect divided by the larger absolute cell-type effect, summarized by the median marker-level ratio within each gene. Supported opposing effects required opposite signs and 95% confidence intervals excluding zero in both populations.

Target-cell sparsity analyses used fixed gene panels stratified by full-data association patterns and balanced across expression tertiles. Reference sets comprised panel genes detected by full-data SC-SEP in the target population, including 36 Sst and 113 Oligo eGenes. We retained 20% of target cells within each donor while preserving the related population at full sampling. Each workflow used its frozen gene-level *P* -value threshold corresponding to full-family BH *q* ≤ 0.05. Retention was summarized by the mean and standard deviation across three masks; unsuccessful fits remained non-detections in the reference denominator.

### Integrative analyses of regulatory architecture

#### GWAS colocalization

We integrated SC-SEP and matched pseudobulk associations with GWAS summary statistics for Alzheimer’s disease (EADB Stage I; Bellenguez et al., 2022), bipolar disorder (Mullins et al., 2021), and schizophrenia (PGC3 primary release; Trubetskoy et al., 2022) using approximate Bayes factor colocalization (Giambartolomei et al., 2014). Analyses considered jointly tested gene–cell type–disease–locus units whose genes overlapped the locus interval. Each comparison used the same intersection of GWAS and eQTL variants, with at least 100 variants. Both eQTL inputs used nominal association *P* values, donor allele frequencies and cell-type-specific donor sample sizes; GWAS inputs used reported effects and squared standard errors.

Prior effect-size standard deviations were 0.15 for expression and 0.2 for case–control GWAS, with *p*_1_ = *p*_2_ = 10^−4^ and *p*_12_ = 10^−5^. Eligible variant sets contained the GWAS lead variant or a proxy with *r*^2^ ≥ 0.8 in the European subset of the 1000 Genomes Phase 3 reference panel (1000 Genomes Project Consortium, 2015). Supported colocalization required PP.H4 ≥ 0.8. Within coverage-qualified PB-only units, we summarized SC-SEP estimates at descriptive PP.H4 cutoffs of 0.70 and 0.75, with the original support threshold retained.

SC-SEP-specific units were classified hierarchically: an additional disease locus when PB had no supported unit at that disease–locus combination; an additional gene assignment when the locus was represented but the disease–gene pair was absent from PB; and an additional cellular context when PB already supported the disease–gene pair. Published support was assessed by matching disease–gene associations and broad cell classes in the supplementary tables of Fujita et al. (2024) and Bryois et al. (2022).

#### Functional enrichment

Functional analyses evaluated pooled, dynamic, overlapping and pooled-only eGene sets using Gene Ontology annotations (Ashburner et al., 2000; Gene Ontology Consortium, 2026) and pathway annotations, including KEGG (Kanehisa et al., 2016). Overrepresentation used one-sided hypergeometric tests. Pooled analyses used annotated genes with valid pooled results as the background; dynamic analyses used annotated genes with valid pooled and dynamic results. Dynamic and pooled-only sets were compared using two-sided Fisher’s exact tests.

Benjamini–Hochberg correction was applied across the three cellular contexts within each annotation library and gene-set family, with direct comparisons corrected separately. The oligodendrocyte synaptic-theme set comprised the union of dynamic eGenes assigned to four synaptic structural annotations.

#### Expression-matched comparisons of genetic sharing

Expression-matched panels used donor-equal mean log_2_(CPM + 0.5) profiles, requiring absolute expression differences of at most 0.5 log_2_ units in both Pvalb–Sst and OPC–Oligo. Stricter matching used 0.25 units. Panel membership was determined using a fixed donor half, and expression correlations were calculated across all paired donors.

For each gene testable in all four cell types, we formed the deduplicated union of their SC-SEP lead cis variants and retrieved the corresponding working effects and standard errors in all four populations. Comparisons used identical markers and counted alleles. Pair-specific multivariate adaptive shrinkage models (Urbut et al., 2019) with chromosome-held-out priors and error correlations generated 512 posterior draws per record. Informative records required a local false sign rate ≤ 0.05 in at least one cell type of each pair.

Genetic sharing was the posterior probability of same-direction effects differing by at most twofold in magnitude. Probabilities were averaged across eligible markers within genes and then equally across genes. Confidence intervals used 9,999 chromosome-block bootstrap samples, and paired sharing contrasts used exact two-sided sign flips of chromosome-level sums.

#### Locus-level analyses and chromatin integration

At STX6, we jointly modeled the Pvalb lead indel and Oligo lead SNP to estimate their retained associations across cell types after accounting for their correlated genotypes. Both variants were included in the original cell-type-specific Poisson working-REML models, retaining the offsets, covariates and donor random intercepts. Joint coefficients and standard errors were obtained from the fitted models and inverse working information. Regional linkage disequilibrium was calculated as squared genotype correlations in 264 donors common to all four populations.

The ADAM10 regional follow-up used pseudobulk ln(CPM+0.5) phenotypes from 303 paired OPC–Oligo donors. Cell-type phenotypes and their equal-weight mean were standardized by their sample standard deviations and analyzed using covariate-adjusted regression with HC3 standard errors. Regional effects and variances were integrated with GWAS statistics using approximate Bayes factor colocalization.

Public chromatin data provided cellular regulatory context. At ADAM10, lead variants and high-LD proxies were intersected with hg38 OPC and Oligo accessible-chromatin peaks. Processed signal tracks from three cohorts in brainSCOPE (Emani et al., 2024) were summarized over the relevant regions and normalized by each track’s genome-wide signal integral. At STX6, H3K27ac peak measurements from GSE239660 (Kozlenkov et al., 2024) were normalized by sample-wide peak totals and transformed as log_2_(10^6^*v*/∑ *v* + 0.5). Peaks overlapping the Oligo lead variant or linked PSP GWAS variant were compared across five paired OPC–mature oligodendrocyte samples.

## Author contributions

Z.C. and M.G. designed the study. Z.C. developed the statistical methods and led the data analysis.

Z.C. and Y.S. contributed to software development and figure preparation and maintained the GitHub repository. M.G. supervised the study. Z.C. wrote the initial draft. All authors contributed to writing and revising the manuscript.

## Data and code availability

Single-nucleus RNA-sequencing and genotype data were obtained through the brainSCOPE resource (Emani et al., 2024). Access to controlled data is subject to the requirements of the corresponding PsychENCODE repositories. The sources of the GWAS summary statistics are cited in Methods. Public OPC and oligodendrocyte chromatin accessibility tracks used for the ADAM10 analysis are available through brainSCOPE. The H3K27ac data used for the STX6 analysis are available from

GEO under accession GSE239660. Release of the CARVE analysis code and derived summary results through GitHub is planned for a subsequent version.

