## Supplementary Information for "CARVE: State-Aware Single-Cell eQTL Mapping Guides Cell-Type Resolution in the Human Prefrontal Cortex"

**Supplementary Fig. 1 | Donor representation and eGene discovery**

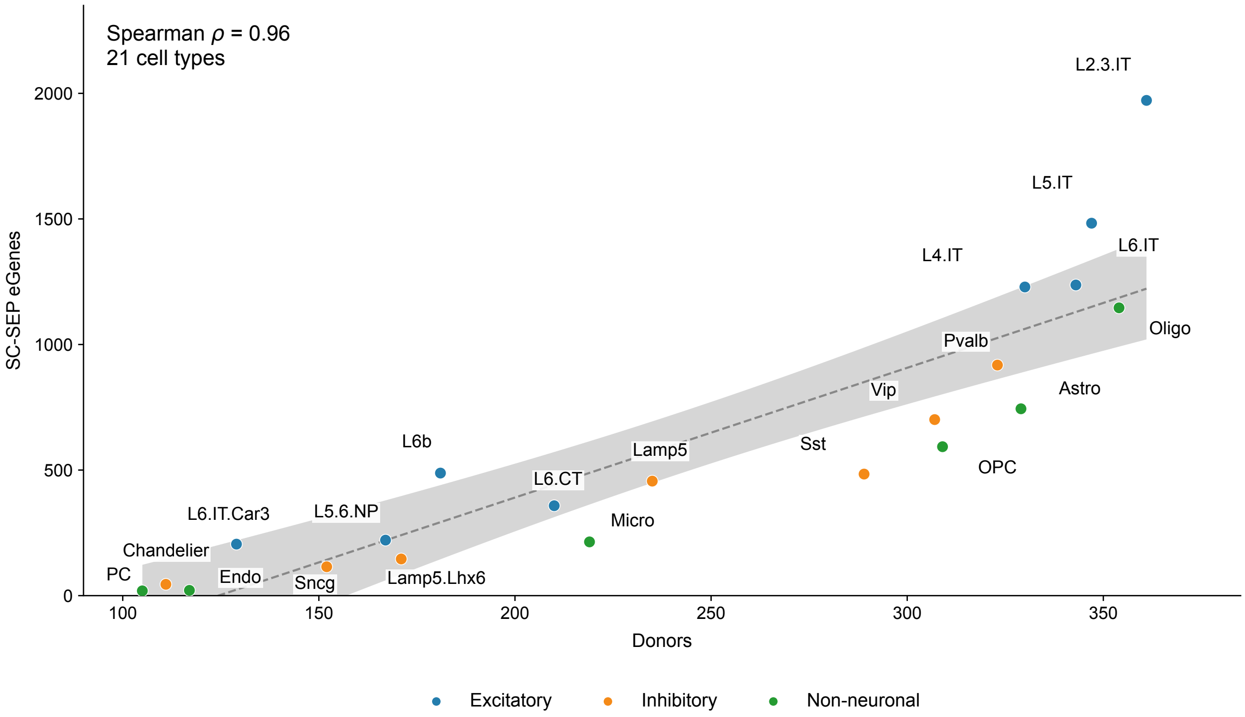



Each point is a cell type; shaded band: 95% interval for the fitted OLS mean.

**Supplementary Figure 1. Donor representation and eGene discovery across PFC cell types.** SC-SEP eGene counts versus donor numbers across 21 cell types. Each point represents one cell type; colours denote major cellular classes. The dashed line and shaded band show the fitted ordinary least-squares mean and its pointwise 95% confidence interval. The annotation reports the across-cell-type Spearman correlation.

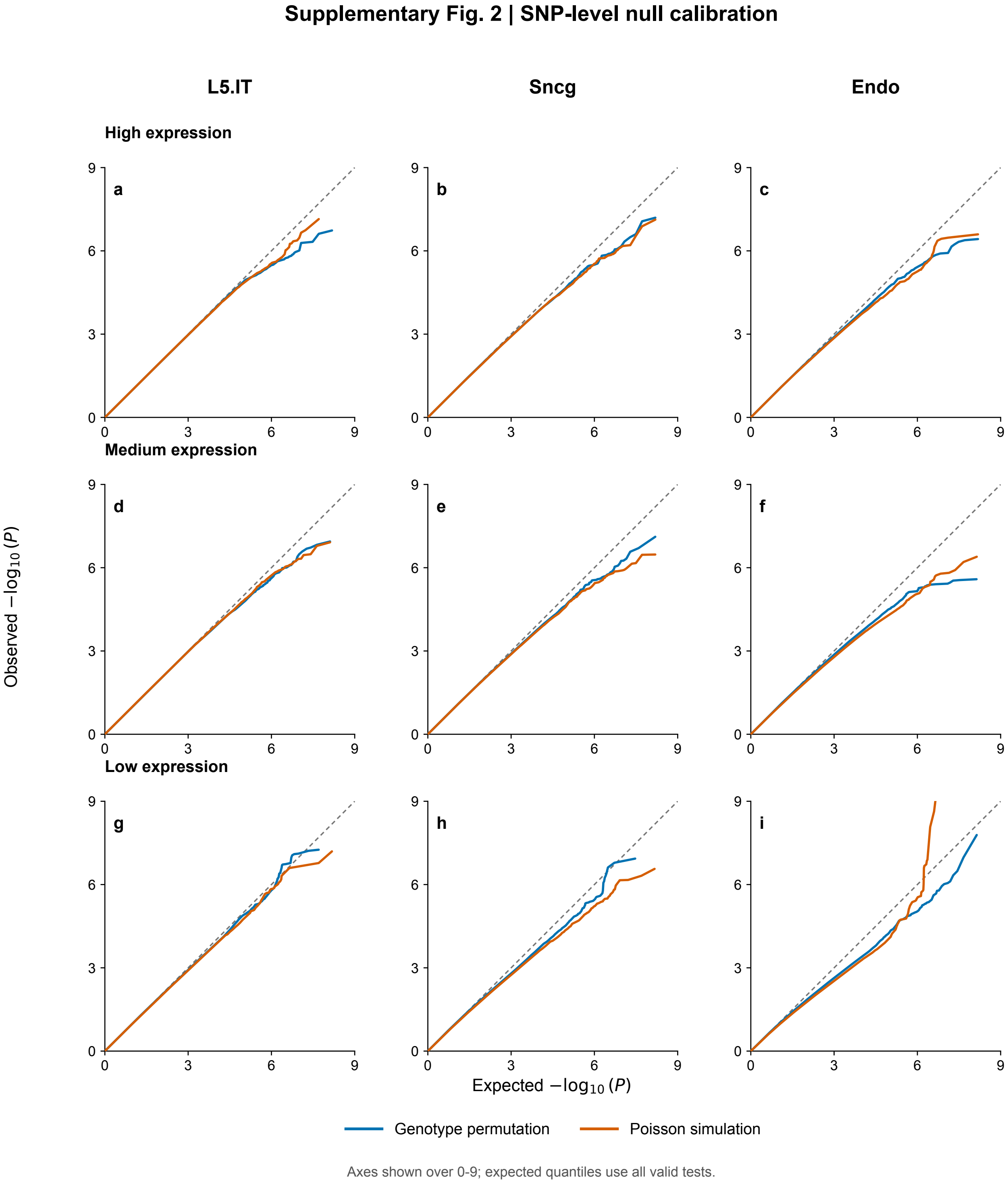



**Supplementary Figure 2. Expression-stratified SNP-level null calibration.** QQ plots of SNP-level $P$ values from donor-genotype permutations (blue) and Poisson null simulations (orange). Columns show L5 IT, Sncg and endothelial cells; rows show high, medium and low expression tertiles. Each tertile and cell type includes 80 genes, with 500 replicates per gene and experiment. Dashed lines indicate the uniform-null expectation.

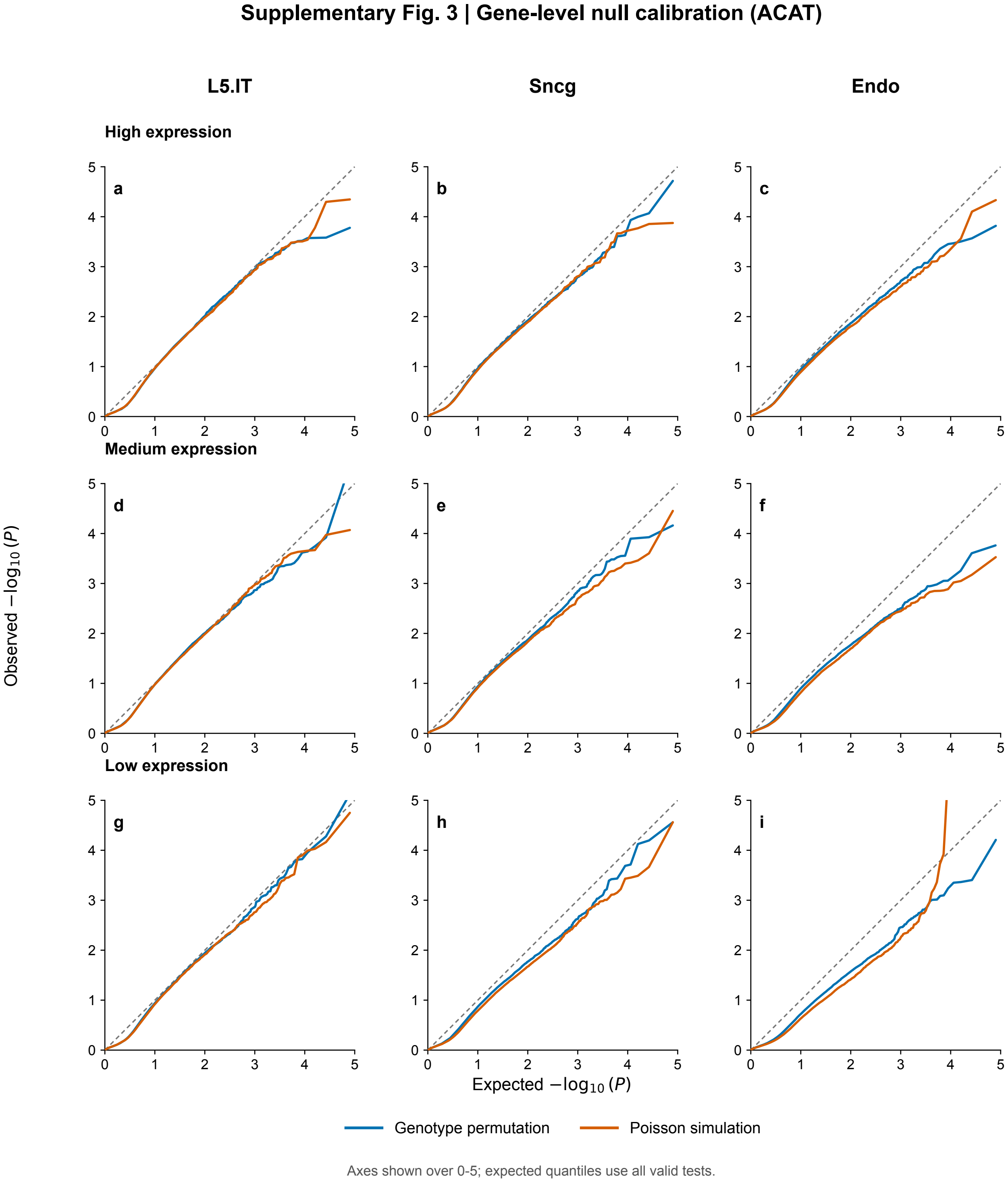



**Supplementary Figure 3. Expression-stratified gene-level null calibration.** QQ plots of gene-level $P$ values obtained by ACAT aggregation across cis variants, using the genes, experiments and panel arrangement in Supplementary Fig. 2. Blue and orange curves denote genotype permutation and Poisson simulation, respectively. Dashed lines indicate the uniform-null expectation.

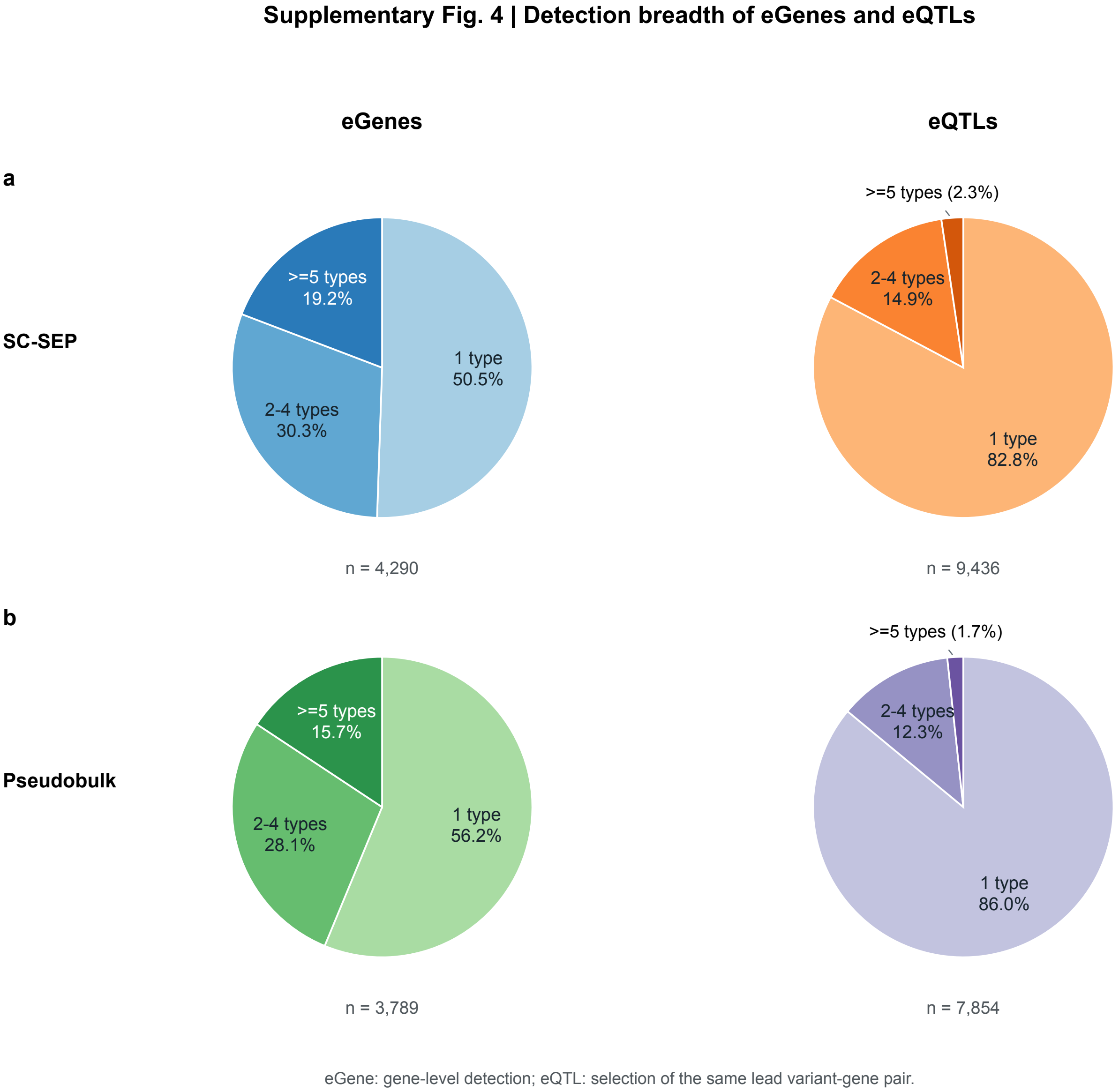



**Supplementary Figure 4. Cross-cell-type detection breadth of eGenes and lead eQTLs. a,b,** Numbers of cell types detecting each unique eGene or selecting each exact lead variant–gene pair in SC-SEP (a) and PB (b). Sectors indicate one, two to four, or $\geq 5$ cell types. SC-SEP catalogs contain 4,290 unique eGenes and 9,436 lead pairs; PB catalogs contain 3,789 and 7,854, respectively.

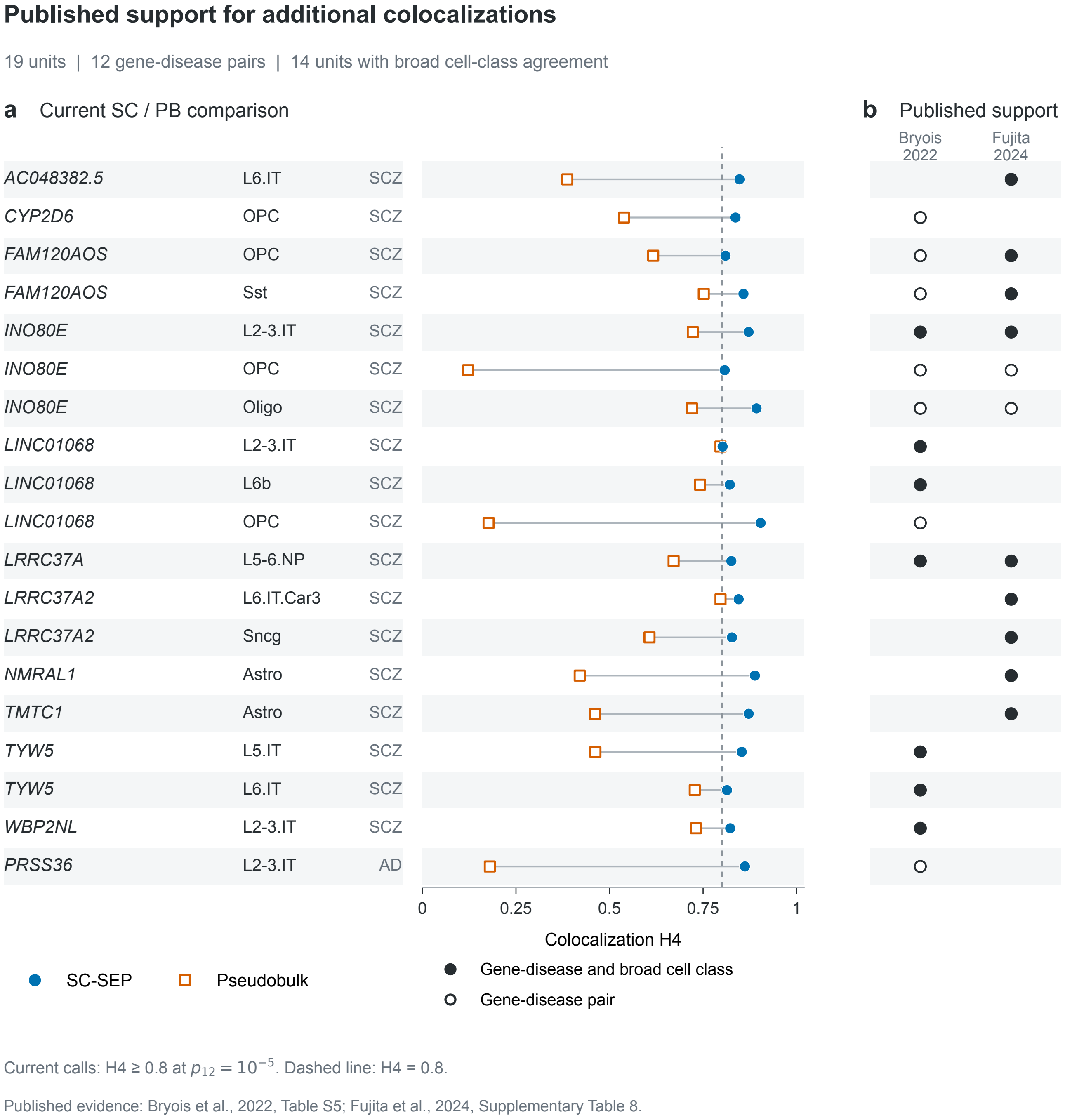


**Supplementary Figure 5. Published support for additional SC-SEP colocalizations. a,** SC-SEP and PB PP.H4 estimates for 19 SC-SEP-specific units matching 12 published disease–gene pairs; dashed line, PP.H4 =0.8. **b,** Support in Bryois et al. (2022) and Fujita et al. (2024). Filled circles indicate agreement in disease–gene association and cell class; open circles indicate support in another class. Blank positions have no matched table entry.

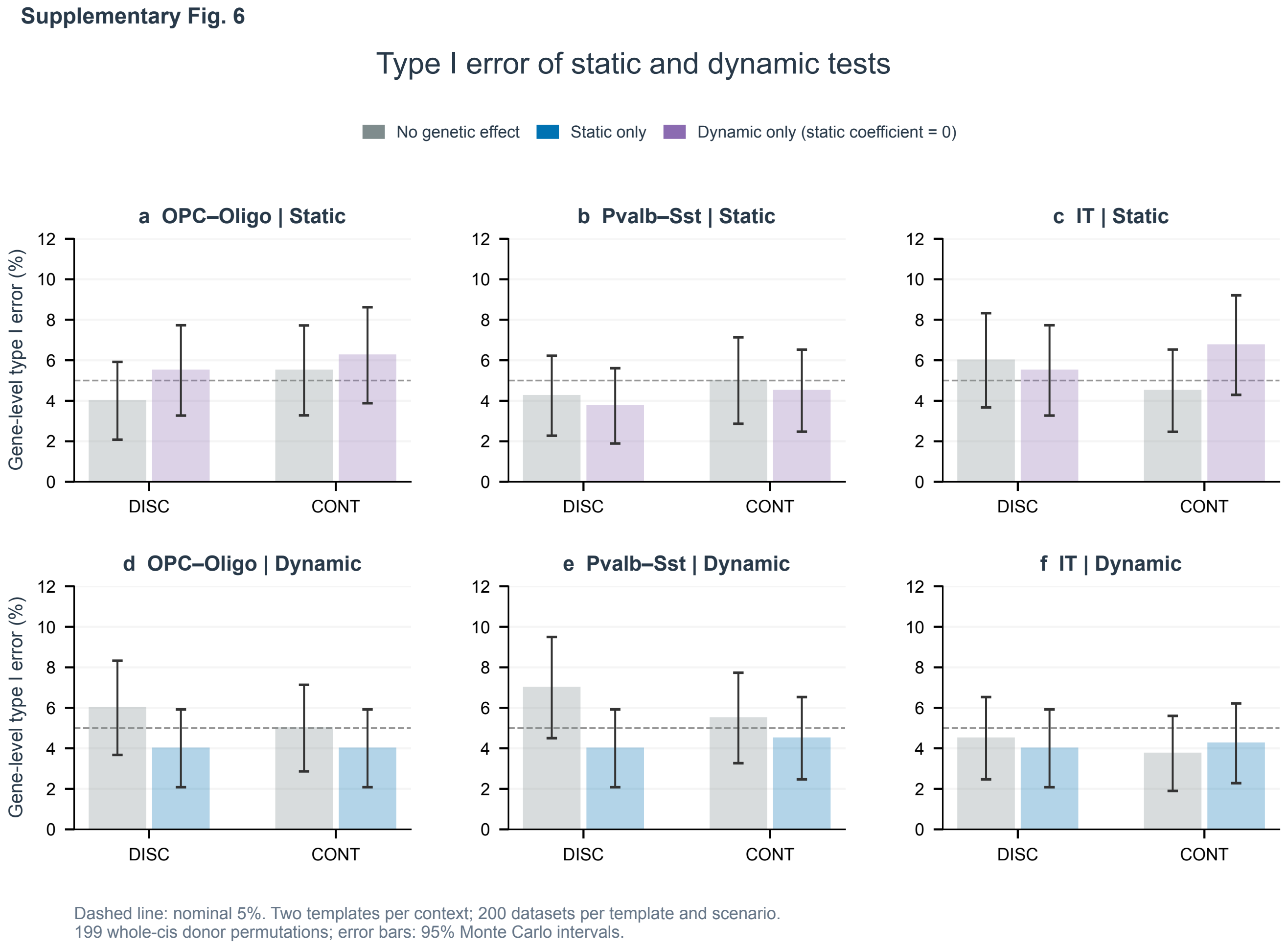


**Supplementary Figure 6. Calibration of main-effect and interaction tests across cellular contexts.** **a–c,** Main-effect tests; **d–f,** interaction tests in OPC–Oligo, Pvalb–Sst and IT. SC-DISC uses binary contrasts for two-population analyses and ordered coding for IT; SC-CONT uses continuous state. Colours distinguish generating scenarios with the tested component null. Dynamic-only generation sets the main coefficient to zero at the reference state. Each bar averages two templates with 200 Poisson datasets per template and 199 whole-cis donor permutations per dataset. Error bars show pointwise normal-approximation 95% Monte Carlo intervals; dashed lines mark nominal 5%.

**Supplementary Fig. 7**

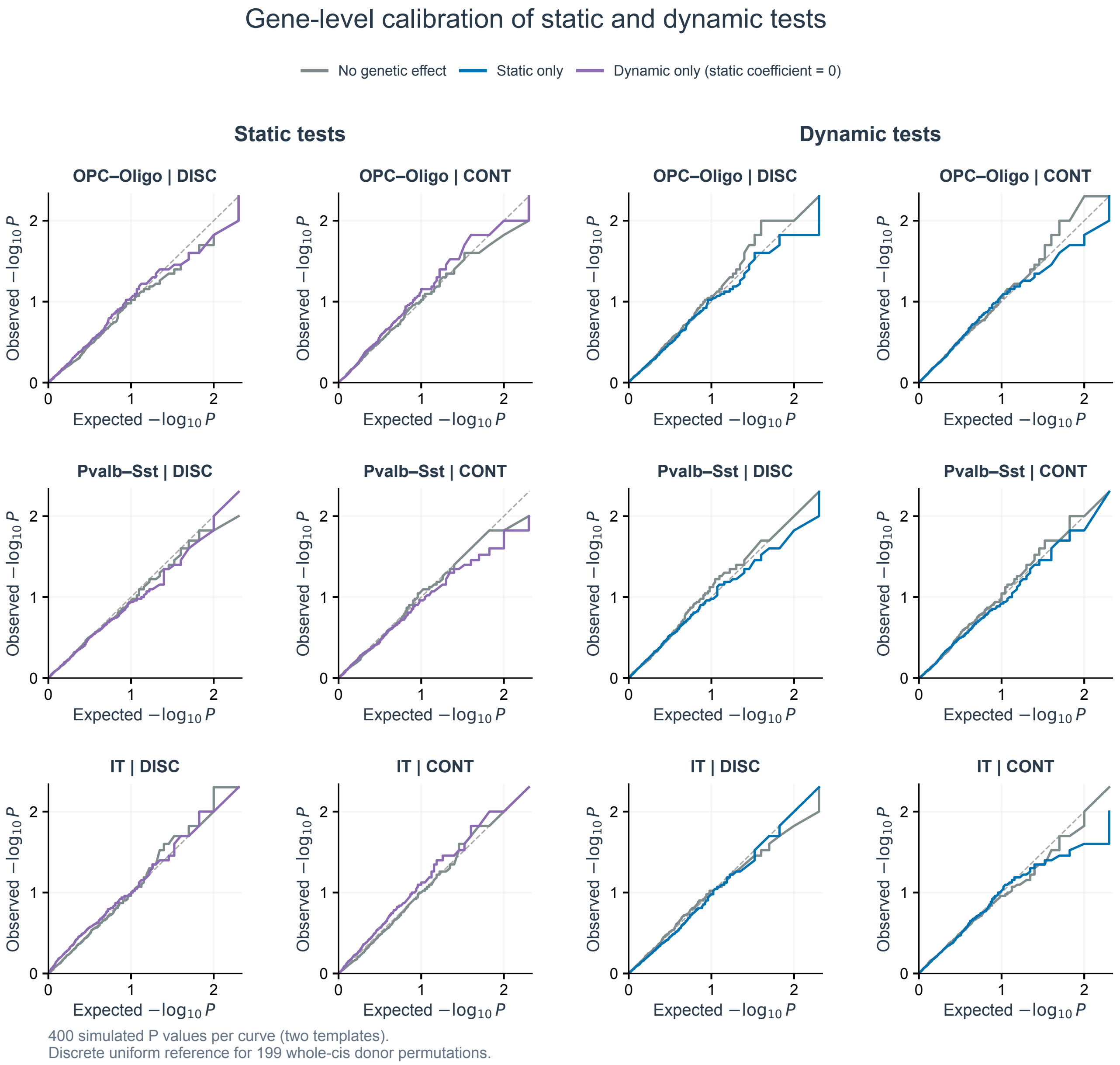


**Supplementary Figure 7. Gene-level calibration of main-effect and interaction tests.** Rows show OPC–Oligo, Pvalb–Sst and IT; columns show main-effect and interaction tests under SC-DISC and SC-CONT, as defined in Supplementary Fig. 6. Grey denotes no genetic effect; purple shows main-effect tests under dynamic-only generation, and blue shows interaction tests under constant-effect generation. Each curve contains 400 gene-level permutation $P$ values. Expected quantiles use the discrete uniform reference $1/200, \ldots, 1$.

**Supplementary Fig. 8**

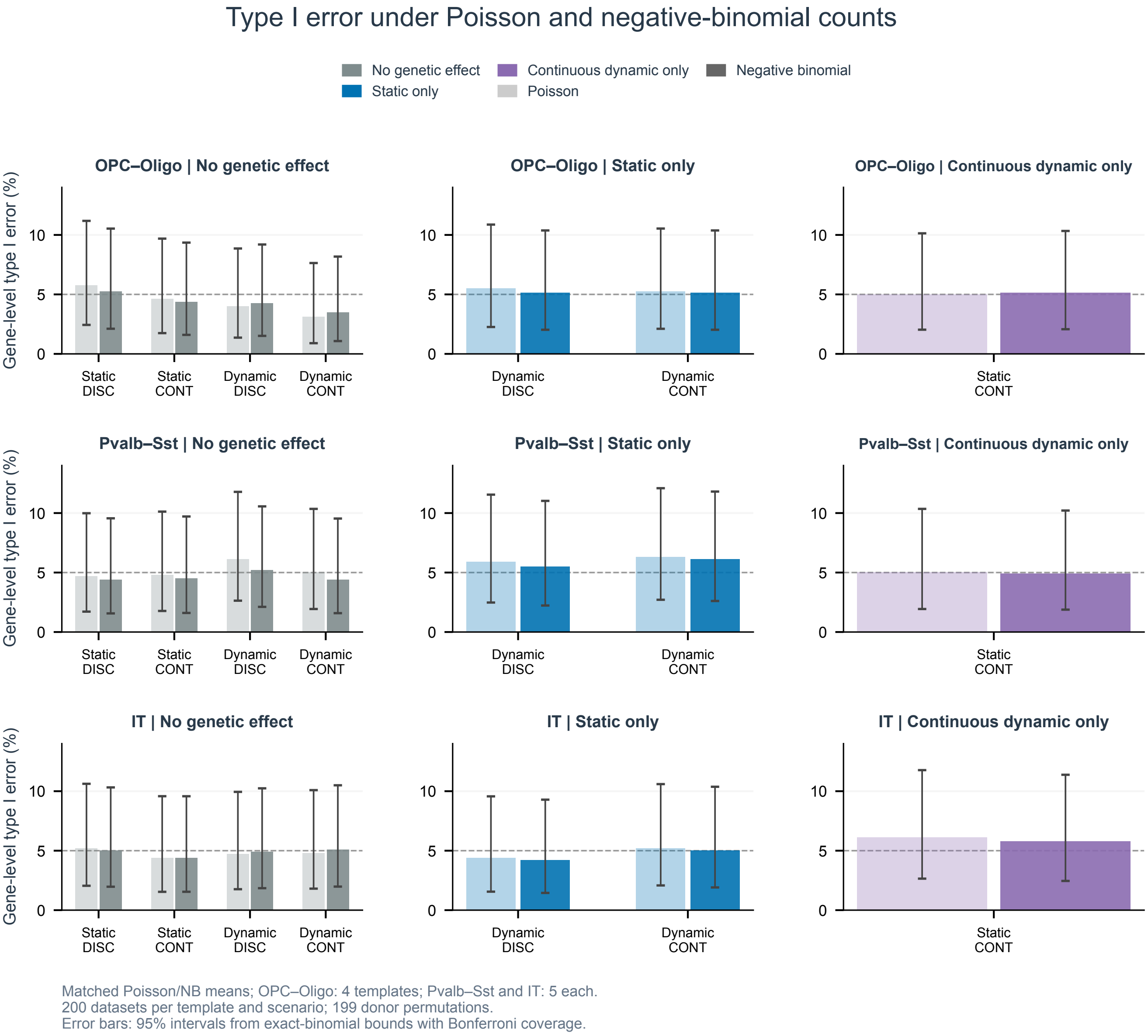



**Supplementary Figure 8. Main-effect and interaction tests under Poisson and negative-binomial sampling.** Rows show cellular contexts; columns show no-effect, constant-effect and continuous-dynamic-only scenarios. Paired Poisson and NB2 simulations share expected means. Four OPC–Oligo and five templates each for Pvalb–Sst and IT contribute 200 datasets per scenario and distribution. All datasets use Poisson working-score inference with 199 donor permutations. Bars show equal-template rejection rates for null components at $P \leq 0.05$. Error bars average Bonferroni-adjusted template-wise exact-binomial bounds to form 95% Monte Carlo intervals. SC-DISC and SC-CONT definitions follow Supplementary Fig. 6.

**Supplementary Fig. 9**

Dynamic-test calibration across five null settings

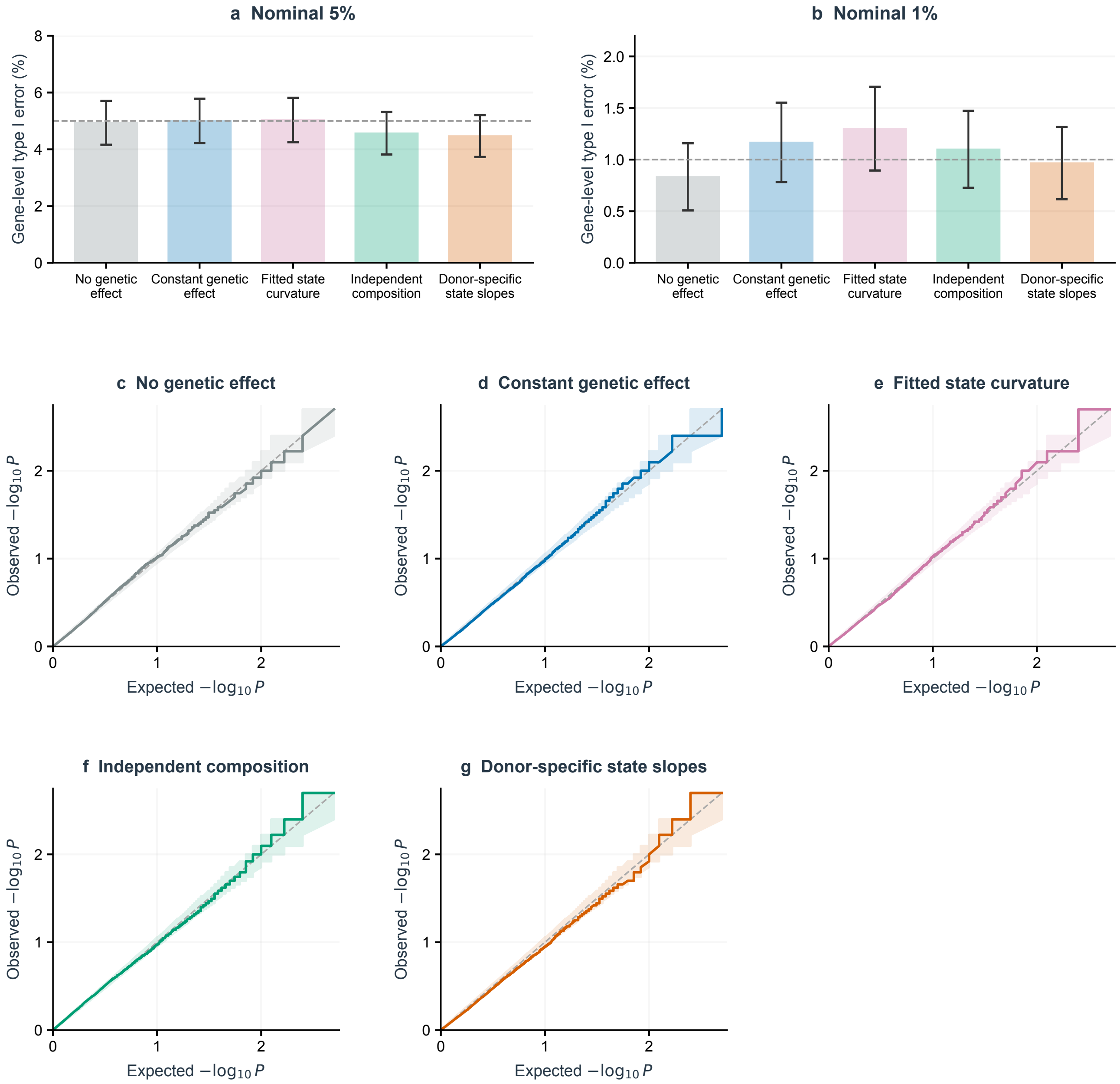


Three fixed cis windows; 1,000 simulations per window and setting; 499 donor permutations.
Bars: mean rejection with 95% Monte Carlo intervals. QQ shading: pointwise 95% bands.

**Supplementary Figure 9. Dynamic-test calibration across five null settings.** **a,b,** Gene-level rejection at nominal 5% and 1%. **c–g,** QQ plots under no genetic effect, constant genetic effect, fitted state curvature, genotype-independent cellular composition and donor-specific state slopes. Three fixed cis windows each contribute 1,000 datasets per setting and 499 donor permutations per dataset. Bars show equal-window means with pointwise normal-approximation 95% Monte Carlo intervals. QQ plots use the discrete uniform reference $1/500, \ldots, 1$, with pointwise 95% order-statistic bands.

**Supplementary Fig. 10**

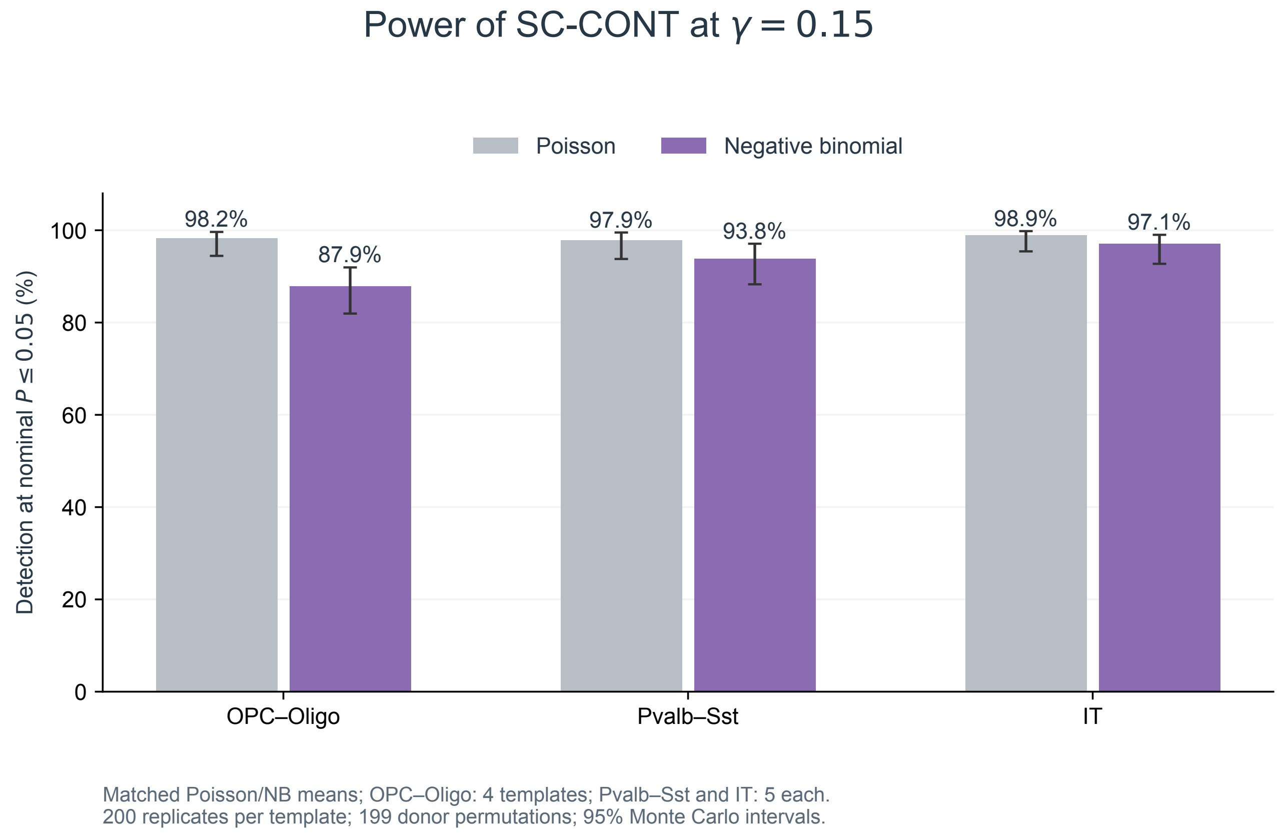


**Supplementary Figure 10. SC-CONT detects continuous genotype-by-state effects.** Detection rates at $\gamma = 0.15$ under paired Poisson and NB2 sampling with identical expected means. Four OPC–Oligo and five templates each for Pvalb–Sst and IT contribute 200 datasets per distribution. All datasets use Poisson working-score inference and 199 whole-cis donor permutations. Bars show equal-template detection at gene-level $P \leq 0.05$; 95% Monte Carlo intervals use the template-wise exact-binomial procedure described in Supplementary Fig. 8.

**Supplementary Fig. 11 | Donor-paired support for OPC–Oligo dynamic effects**

185 SC-CONT-selected eGenes; 303 paired donors

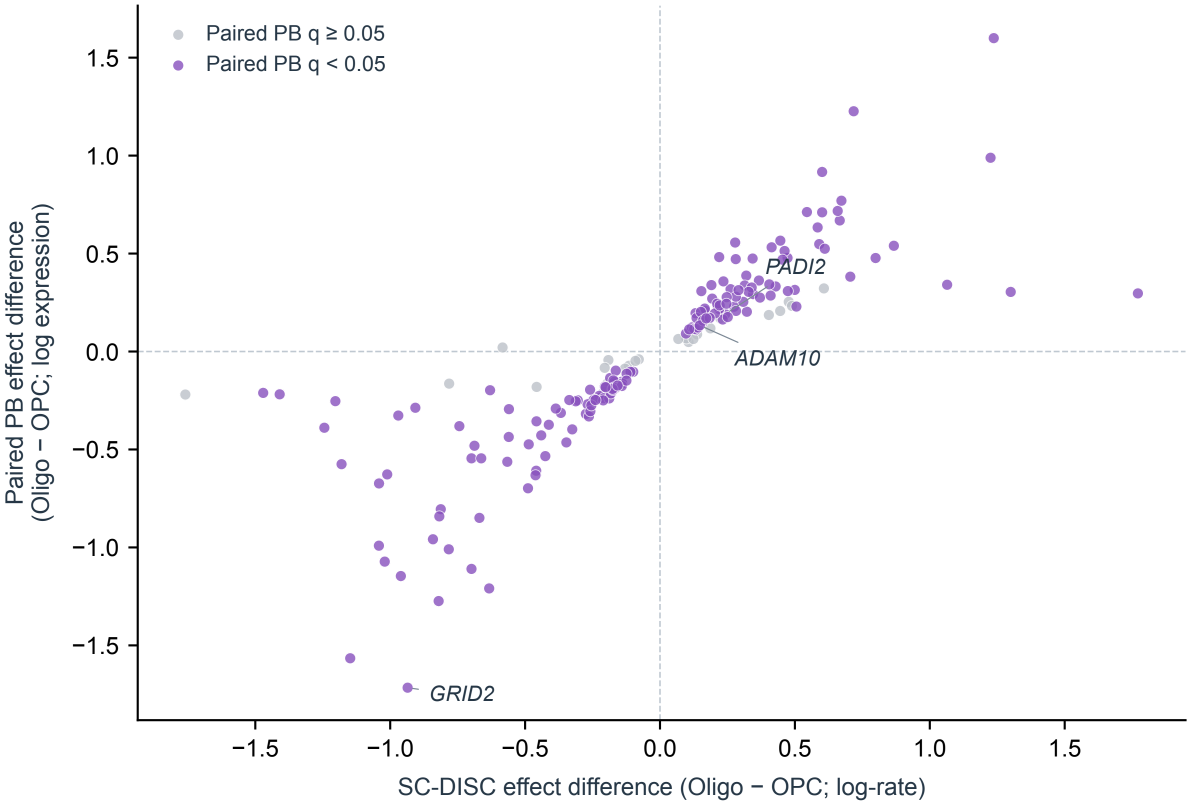



Direction agreement: 184/185 (99.5%)  Paired PB support: 159/185 (85.9%)

Same lead variant and counted allele; BH correction across the selected 185 genes.

**Supplementary Figure 11. Donor-paired estimates support oligodendroglial dynamic effects.** Each point represents one of 185 SC-CONT dynamic eGenes at the same variant and aligned allele. SC-DISC Oligo-minus-OPC log-rate effects are compared with genotype effects on paired $\ln(\mathrm{CPM} + 0.5)$ differences, adjusted for covariates in 303 donors. Purple denotes BH $q < 0.05$ across the 185 follow-up tests. *GRID2*, *ADAM10* and *PADI2* are labelled.

**Supplementary Fig. 12**

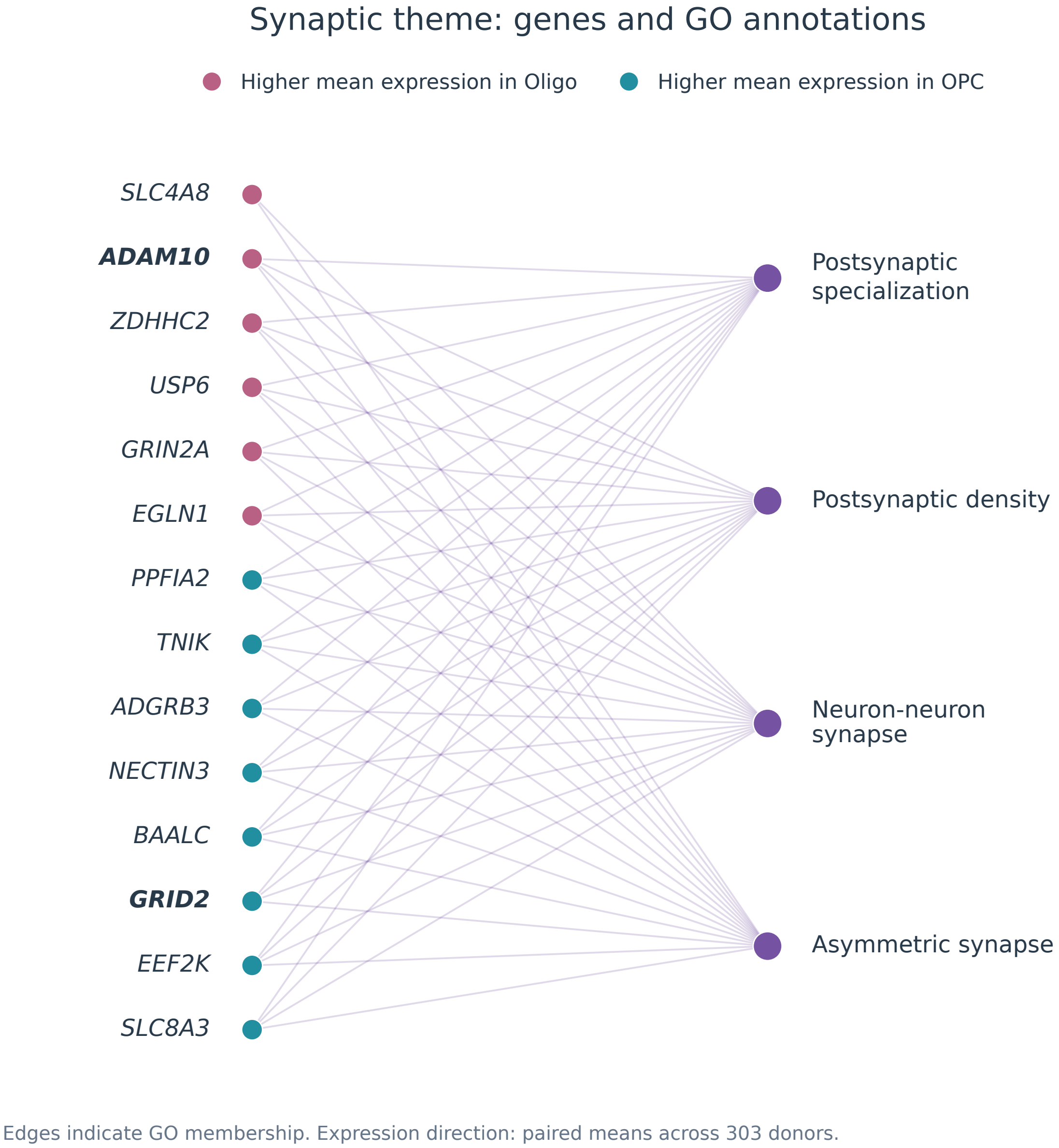


**Supplementary Figure 12. Dynamic eGenes contributing to synaptic structural annotations.** The network links 14 SC-CONT dynamic eGenes to four synaptic GO cellular-component terms. These genes form the union of term-associated dynamic eGenes; edges indicate annotation membership. Rose and teal denote higher mean expression in Oligo and OPC, respectively, based on paired $\log_2(\mathrm{CPM} + 0.5)$ expression in 303 donors. *GRID2* and *ADAM10* are highlighted in bold.

**Supplementary Fig. 13**

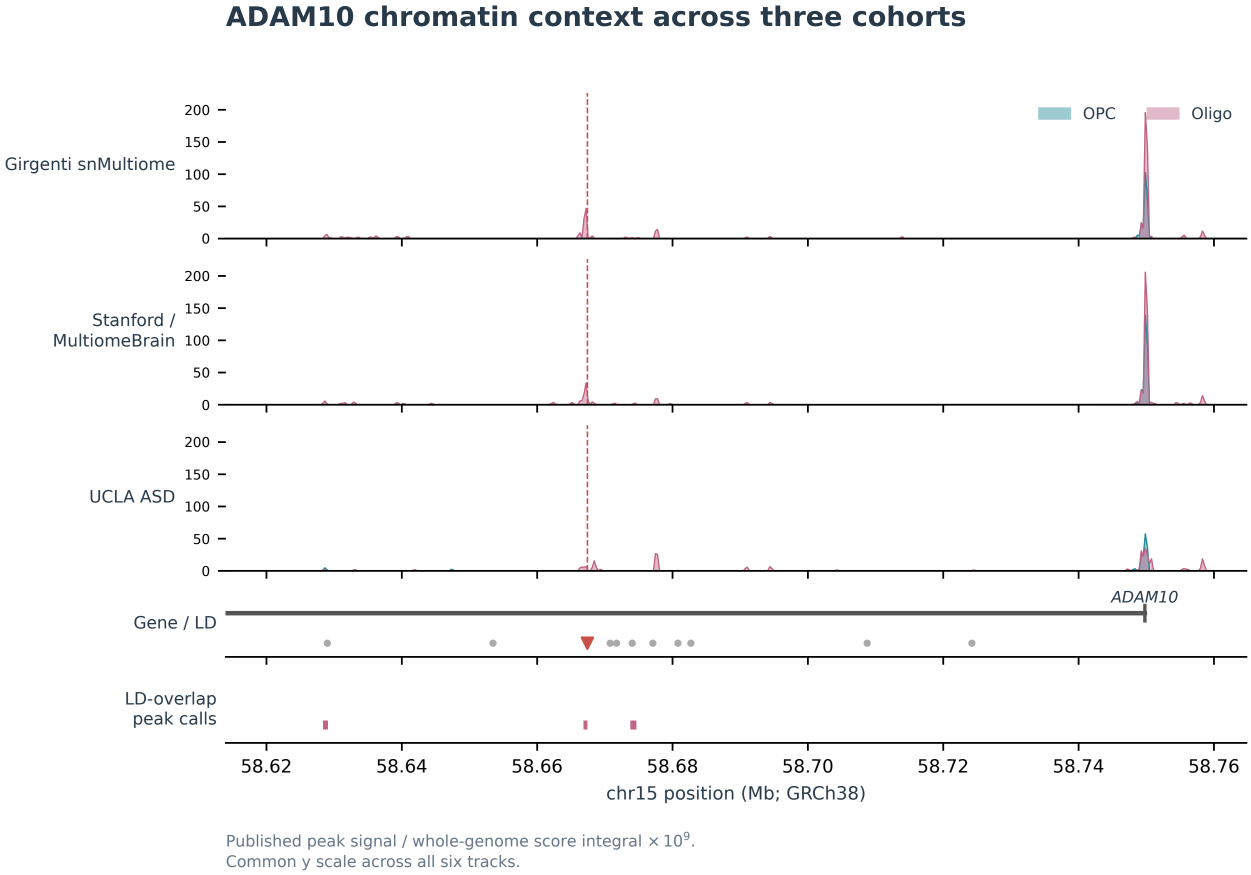



**Supplementary Figure 13. Chromatin accessibility at ADAM10 across three cohorts.** Public brainSCOPE (Emani et al., 2024) OPC and Oligo tracks from Girgenti snMultiome, Stanford/MultiomeBrain and UCLA ASD are shown on a common scale. Signals are normalized by each track's genome-wide integral and multiplied by $10^9$. Red marks chr15:58,667,422; grey dots indicate variants with $r^2 \geq 0.8$ to the lead in 358 study donors. The bottom track shows overlapping peak calls. Coordinates: GRCh38.

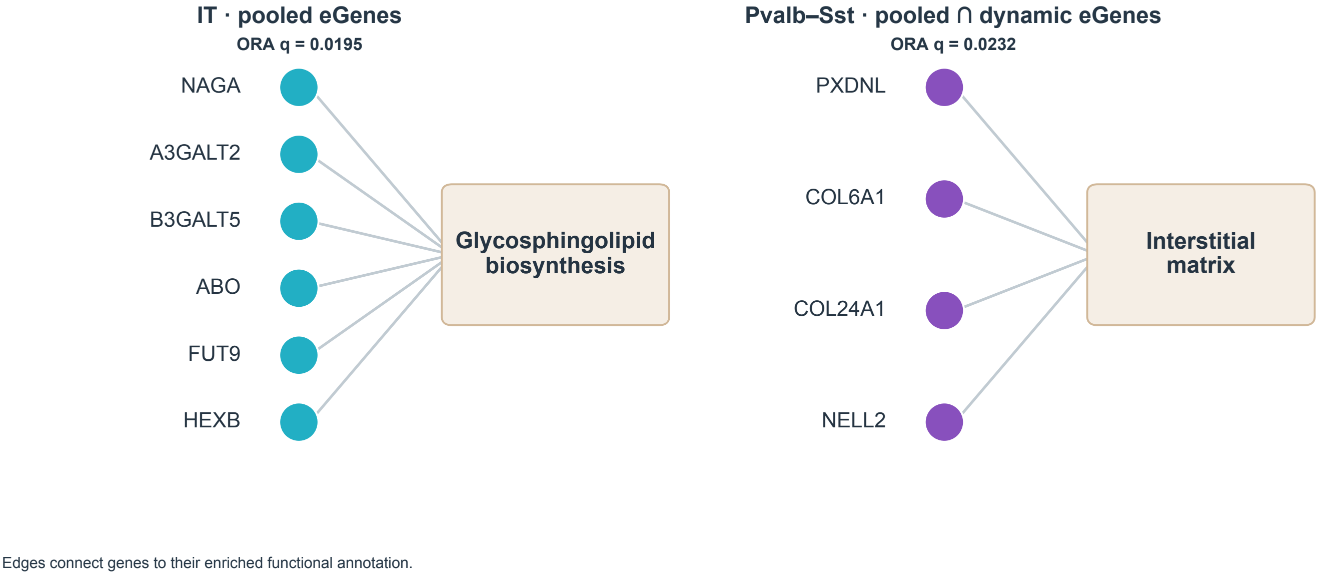



**Supplementary Figure 14. Genes contributing to neuronal functional enrichments.** Networks connect six IT SC-POOLED eGenes to glycosphingolipid biosynthesis and four Pvalb–Sst pooled–dynamic overlap genes to interstitial matrix. Edges indicate annotation membership. Enrichment uses one-sided hypergeometric tests with BH correction across cellular contexts within each annotation library and gene-set family.

*References cited in this supplement are listed in the main manuscript.*
